# MIXaTCR: Predicting TCR-Peptide Binding via Mutual Information-Weighted Cross-Attention

**DOI:** 10.64898/2026.12.03.771213

**Authors:** Sushmita Paul, Shailendra Kumar Gupta, Julio Vera

## Abstract

Identification of the peptides that are recognized by a T-cell receptor (TCR) is critically important for cancer immunotherapy, vaccine design, and for understanding the adaptive immune response. The recognition interface is formed jointly by the CDR3*α* and CDR3*β* loops of the receptor and by the peptide presented on the major histocompatibility complex. However, most of the existing sequence-based predictors utilize only the *β* chain, and thereby discard a part of the recognition surface. Further, all the residue positions of a CDR3 loop do not contribute equally to the binding, which has not been explored previously in the design of attention-based architectures. Assigning weight to the residue positions prior to the computation of attention can play an important role in TCR-peptide binding prediction. In this study, a novel method is developed in which the paired CDR3*α*, CDR3*β* and peptide sequences are modelled jointly. Every residue is represented by a 26-dimensional vector that combines the one-hot identity of the residue along-with the five Atchley factors, and the position information is incorporated through rotary position embedding. Three parallel cross-attention pathways are used to model the three interaction surfaces of the trimolecular complex, that is, *α*-*β* co-recognition, *α*-peptide contact and *β*-peptide contact. A weight is assigned to every residue position on the basis of the mutual information based maximum relevance-minimum significance (MRMS) criterion, in which the relevance of a position to the binding label and its significance with respect to the other positions are combined through a tunable parameter *σ*_w_. To establish the efficiency of the proposed approach, it has been applied to three TCR-peptide binding data-sets, namely CROSSTCR, VDJdb and McPAS-TCR, under three tasks of increasing stringency, and is also compared with the other existing methods. An epitope-identity control is introduced in order to quantify the part of the performance that can be attained without using the receptor. A structure and molecular dynamics based validation of the attention weights is also performed, and the detailed analysis of the attention-derived residue pairs is reported.

**Graphical Abstract:** 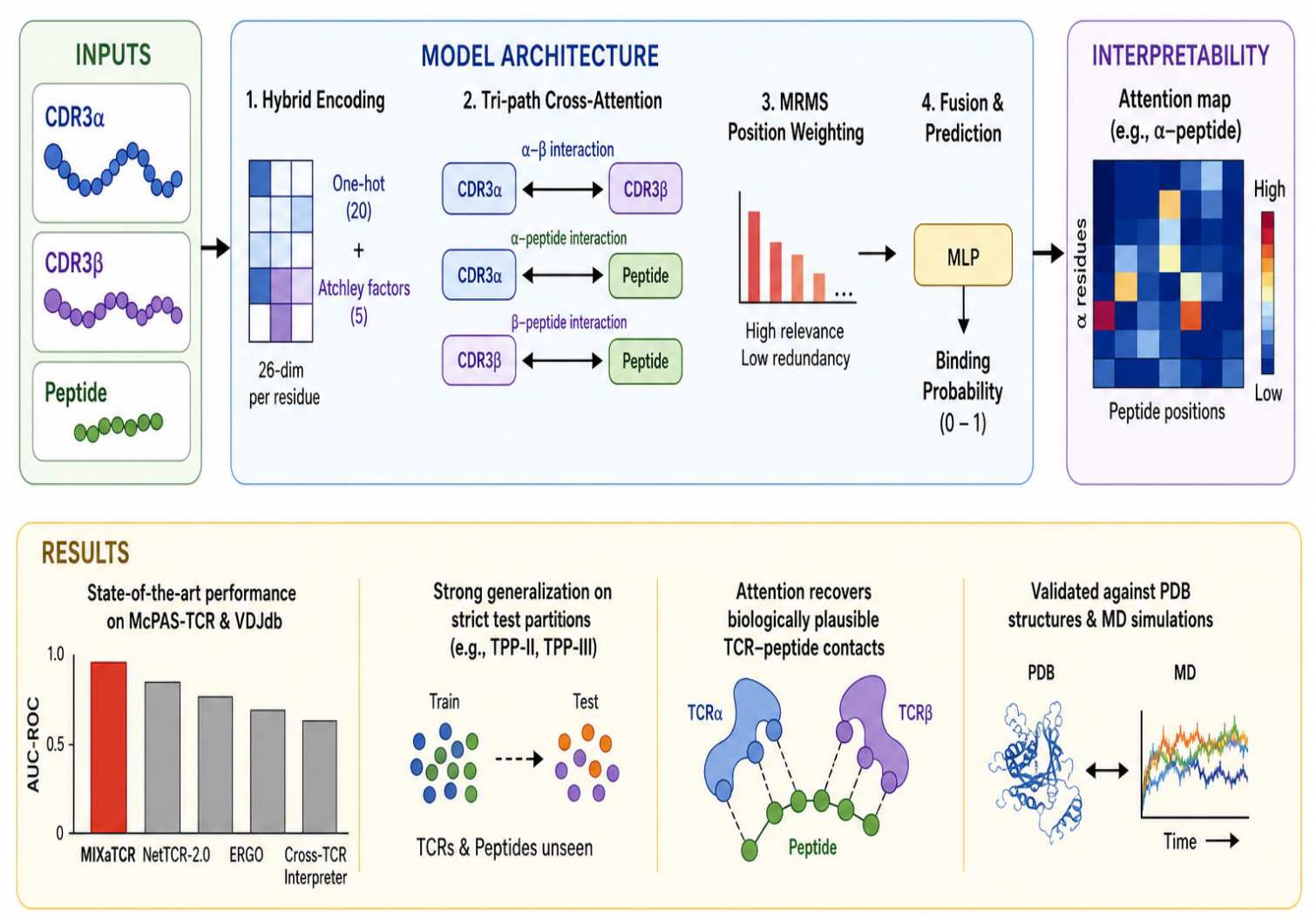

**Highlights:**

- The paired CDR3*α*, CDR3*β* and peptide sequences are modelled jointly through three parallel cross-attention pathways.
- A mutual information based MRMS criterion is used to assign weight to every residue position prior to the fusion step.
- An epitope-identity control is introduced to quantify the part of the performance that is attainable without the receptor.
- The attention weights are validated against PDB crystal structures and molecular dynamics trajectories.

## 1. Introduction

The adaptive immune system discriminates self from non-self through the recognition of short peptide antigens, which are presented on the major histocompatibility complex (MHC) molecules, by the heterodimeric T-cell receptor (TCR) [8]. A TCR is composed of an *α* and a *β* chain, and the third complementarity-determining regions of these two chains, that is, CDR3*α* and CDR3*β*, form the dominant contacts with the peptide. Computational identification of the peptides that are recognized by a given receptor has therefore become a fundamental task in cancer immunotherapy, vaccine design, and in the interpretation of the immune repertoires that are sequenced by high-throughput methods [21, 30].

The *αβ* T-cell receptor recognizes the peptide-MHC complex through a conserved diagonal docking topology. In this topology the germline-encoded CDR1 and CDR2 loops of V*α* and V*β* engage the *α*-helices of the MHC, whereas the somatically rearranged CDR3*α* and CDR3*β* loops converge over the bound peptide and dominate the antigen specificity [26, 14]. The two CDR3 loops, however, do not act independently of each other. At the apex of the receptor they come into direct juxtaposition and jointly form a pocket that cradles the central side chain of the peptide, so that the contacts between CDR3*α* and CDR3*β* co-define the geometry of the recognition [35]. This coupling extends to the pairing of the chains itself, as matched loop lengths and complementary side-chain chemistries are required for the stable assembly of the heterodimer, and the structural strain between mismatched loops produces measurable pairing restrictions [2, 28, 42].

At the peptide interface, CDR3*β* has classically been considered as the dominant contact loop, which supplies most of the hydrogen bonds, salt bridges and cation-*π* interactions with the central residues of the peptide. Recent cryo-EM structures of cancer-relevant receptors place the residues of CDR3*β* at the principal polar and aromatic contacts, whereas CDR3*α* contributes complementary salt-bridge and polar contacts to the adjacent positions [27]. CDR3*α* is nonetheless not a passive partner. It forms characteristic anchoring contacts, and in several antiviral repertoires the motifs of CDR3*α* are more dominant than those of CDR3*β* in driving the epitope-specific selection [22, 23]. Therefore, CDR3*α*-CDR3*β*, CDR3*α*-peptide and CDR3*β*-peptide constitute three distinct but mutually constrained interaction surfaces, which provides a biological rationale for an architecture that models the three pairings as separate and simultaneously learned attention streams rather than collapsing them into a single TCR-peptide channel.

Translation of this biology into an accurate sequence-based predictor is difficult for three reasons. First, the recognition interface is trimolecular in nature and requires the cooperation of both the chains along-with their joint engagement of the peptide. The predictors that use only the *β* chain, as many of the published models do, therefore discard a part of the recognition surface [13, 32]. Second, only a small subset of the residues of a receptor, predominantly within the CDR3 region, makes energetically important contacts with the peptide, and the identity of these residues varies from one receptor to another. Consequently, an encoding scheme that weights all the positions uniformly expends its capacity on the uninformative ones. Third, the public TCR-peptide databases are heavily skewed towards a small set of immunodominant epitopes. A model that memorizes the patterns that are specific to an epitope therefore attains a high performance when the epitopes of the test set are present in the training set, and suffers a sharp drop in performance under a stringent epitope-out evaluation [20, 38]. This last effect has not been quantified systematically in the previous studies, and is addressed in the present work through an epitope-identity control.

In this paper, a method is introduced that addresses all the three concerns. The paired CDR3*α*, CDR3*β* and peptide sequences are modelled jointly. Every residue is encoded by a hybrid 26-dimensional vector which combines the one-hot identity of the residue along-with the five Atchley factors [1], and the position information is injected through rotary position embedding [34]. The core of the architecture is a three-pathway cross-attention block that explicitly models the three interaction surfaces of the trimolecular complex. Finally, a weight is assigned to every residue position on the basis of the mutual information based maximum relevance-minimum significance (MRMS) criterion, which is inspired by the mRMR criterion of feature selection [25]. This criterion up-weights those positions which carry a high mutual information with the binding label and are minimally redundant with respect to the other positions. The contributions of the present study are as follows:

- A tri-path cross-attention architecture is developed which mirrors the geometry of the TCR*α*-TCR*β*-peptide complex by simultaneously modelling the *α*-*β, α*-peptide and *β*-peptide contact patterns.
- A 26-dimensional hybrid residue encoding is used which combines the one-hot identity of the residue along-with the Atchley descriptors, and is augmented with rotary position embedding so that the model generalizes across the variable lengths of the CDR3 loops.
- An information-theoretic position-weighting scheme is proposed in which the importance of a position is learned through a tunable relevance-significance trade-off parameter *σ*_w_, and which provides an interpretable residue-level attribution.
- An epitope-identity control is introduced which quantifies, for every task of every data-set, the part of the performance that is attainable without using any information of the receptor.
- An extensive evaluation is performed on three data-sets under three tasks of increasing stringency, against two state-of-the-art methods, along-with a structure and molecular dynamics based validation of the attention weights.

The remainder of the paper is organized as follows. Section 2 reviews the related work. Section 3 describes the data-sets, the encoding scheme, the cross-attention architecture, the MRMS weighting, and the structural and molecular dynamics based validation protocol. Section 4 reports the results obtained on the three data-sets, the *σ* _w_-sweep, an ablation that isolates the contribution of the MRMS criterion, the epitope-identity control, and the structural validation of the attention-derived contacts. Section 5 discusses the biological implications along-with the limitations, and Section 6 concludes the paper.

## 2. Related Work

Prediction of the peptide that is recognized by a given T-cell receptor remains one of the central open problems of computational immunology. The classical approaches, which are based on sequence alignment and physicochemical descriptors, are limited by the extreme variability of the CDR3 sequences and by the absence of obvious linear patterns at the recognition interface. The field has therefore moved towards deep learning, and the transformer-based architectures have emerged as the dominant paradigm for capturing the distributed and position-aware interactions that govern the binding [3, 10, 32]. Within this paradigm, two lines of work are directly relevant to the present study, namely the sequence-based neural predictors and the cross-attention mechanisms for paired biological sequences, and both of them are reviewed below.

### 2.1. Sequence-based TCR-Peptide Predictors

The earliest sequence-only predictors were built on convolutional architectures over the CDR3*β* region alone, or on recurrent encoders which produced the embeddings of the peptide and the receptor separately and joined them through a multilayer perceptron. NetTCR-2.0 [19, 12] introduced a CNN-based dual-input model, and was among the first to show that the paired *αβ* input improves the performance over the *β*-only input wherever such data are available. ERGO-II along-with its LSTM and autoencoder variants [32, 33] extended this line by demonstrating that the pretrained sequence embeddings transfer effectively to the specificity task. However, both of these rely on recurrent encoders, which expose very little interpretability at the level of the residues. A second group of methods moved towards attention, but with significant architectural compromises. PanPep [7] applies attention over the CDR3*β* region but excludes the *α* chain entirely, AttnTAP [40] introduces attention without transformer-style cross-attention and likewise omits CDR3*α*, DLpTCR [41] adopts a ResNet-based attention rather than transformer attention, and TCR-BERT [39] pretrains a BERT [5] encoder on both the chains but treats the peptide as a separate downstream input rather than modelling the joint interaction. More recent methods have extended attention to the ligand side [38], have added MHC-aware embeddings [18], and have introduced cross-modal attention between the receptor and the peptide in order to expose interpretable contact maps [13]. The last of these is the closest published architecture to the proposed one. However, it reports a limited generalization to the unseen epitopes and does not distinguish the two chains of the receptor internally. To the best of the authors’ knowledge, no existing model decomposes the receptor into separate *α* and *β* pathways while simultaneously modelling their mutual interaction, and no model couples cross-attention with an information-theoretic prior over the positions of the CDR3 region. The proposed method is designed to fill this gap.

### 2.2. Cross-Attention for Biological Sequence Pairs

Transformer cross-attention [37] has become the default mechanism for the paired-sequence biological tasks, as it allows every residue of one sequence to query every residue of its partner, and thereby surfaces the small number of residue-level contacts that dominate the biomolecular interfaces. The successful applications include AlphaFold-Multimer for the prediction of protein-protein interfaces [6], along-with a growing family of antibody-antigen and protein-ligand models. Analogous mechanisms drive the paired-input architectures of machine translation and image-text classification [15, 9, 23], where the same many-to-many alignment problem arises. A practical advantage is computational in nature. When the two modalities are kept as separate sequences, cross-attention scales with the product of the two sequence lengths rather than with the square of their concatenation, which is a meaningful consideration in the present setting where the individual sequences are short whereas the training sets are large. For the prediction of TCR-peptide binding in particular, cross-attention is biologically well motivated, as the interface is sparse and is dominated by a small number of contacts. The existing applications, however, typically use a single input on the receptor side, that is, either CDR3*β* alone or a concatenation of the two chains, and therefore cannot separately resolve the three distinct interaction surfaces that emerge from the biology of the heterodimeric receptor. The proposed method addresses this limitation by extending cross-attention to a three-pathway structure, in which each interaction surface receives its own query-key-value projection whereas a shared peptide encoder couples the two chain-specific streams.

## 3. Materials and Methods

### 3.1. Data Sets and Sample Generation

#### 3.1.1. Data Sets

In this study, the proposed approach along-with three existing methods have been applied to three TCR-epitope binding data-sets, namely CROSSTCR, VDJdb and McPAS-TCR. Each data-set contains the amino acid sequences of the CDR3 region of the *α* and *β* chains of the T-cell receptor, the amino acid sequence of the epitope, and the information of the V and J gene segments and the MHC allele. Only those entries are retained for which the sequences of both the chains along-with the epitope are available, as the proposed approach utilizes the information of both the chains.

All the three data-sets have been downloaded from their respective public repositories in October 2026, and have been processed in the present study through a single pipeline. No published partition of any of the data-sets has been used. For every data-set the paired entries are first retained as stated above, the binding pairs are then made unique with respect to the combination of CDR3*α*, CDR3*β* and epitope, the non-binding samples are generated thereafter in the manner described in Section 3.1.2, and the training set along-with the three test sets are finally generated in the manner described in Section 3.1.3. The sequence of these steps is identical for all the three data-sets, so that the differences that are reported in Section 4 are not attributable to the manner in which the data are prepared. The training set along-with the three test sets that are generated for the CROSSTCR data-set are made available together with the implementation, as stated in the Code and Data Availability section. It is to be noted that the ranges of the lengths of the sequences differ across the three data-sets, as a restriction on the length of the epitope is applied in case of the VDJdb and the McPAS-TCR data-sets, whereas the CROSSTCR data-set is retained in the form in which it is distributed. Following are the details of the data-sets used for this study:

1. *CROSSTCR*: The data-set is obtained from the CROSSTCR resource (https://i.uestc.edu.cn/CROSSTCR/)[16]. It contains 69,744 receptor-epitope pairs across 1,203 unique chain combinations and 2,333 unique epitopes. The length of the CDR3*α* sequences varies from 5 to 20 residues and that of the CDR3*β* sequences from 9 to 23 residues. The epitopes present in this data-set are of 8 and 9 residues.
2. *VDJdb*: The data-set contains curated TCR sequences of known antigen specificity, which are obtained from published specificity assays, and is obtained from the VDJdb database (https://vdjdb.com/)[29]. After retaining the paired entries and the epitopes of 9 residues, the data-set contains 7,224 receptor-epitope pairs across 1,169 unique chain combinations and 95 unique epitopes. The length of the CDR3*α* and CDR3*β* sequences varies from 8 to 20 and from 6 to 20 residues, respectively.
3. *McPAS-TCR*: The data-set is a manually curated catalogue of T-cell receptor sequences that are associated with pathology, and is obtained from the McPAS-TCR database (https://friedmanlab.weizmann.ac.il/McPAS-TCR/)[36]. After retaining the paired entries and the epitopes of 9 residues, the data-set contains 15,204 receptor-epitope pairs across 2,500 unique chain combinations and 176 unique epitopes. The length of the CDR3*α* and CDR3*β* sequences varies from 6 to 20 and from 7 to 21 residues, respectively.

#### 3.1.2. Generation of Non-Binding Samples

The databases under study report only the binding pairs, that is, only the positive samples are available. Therefore, the non-binding samples are generated internally by random sampling, following the procedure adopted in ERGO-II [32]. In order to generate a non-binding sample, two pairs are selected at random from the data. The sequences of the CDR3*α* and CDR3*β* chains along-with the V and J gene segments are taken from the first pair, whereas the epitope along-with the MHC allele is taken from the second pair. These values are merged to form a new pair, which is retained as a non-binding sample only if the resulting combination of CDR3*α*, CDR3*β* and epitope is not reported as a binding pair anywhere in the data. The sampling is performed separately within the training set and within each of the test sets, so that no generated pair is shared between them.

In case of the training set, the number of non-binding samples generated is five times the number of binding samples for all the three data-sets. In case of the test sets, the non-binding samples are generated for every receptor that satisfies the condition of the respective task. In TPP-I and TPP-II, nearly every receptor of the test set is associated with at least one binding pair, and the proportion of non-binding samples obtained is therefore close to five. Whereas, in case of TPP-III the number of receptors that satisfy the condition of the task is considerably larger than the number of binding pairs that satisfy it, as a binding pair of this task requires both the receptor and the epitope to be absent from the training set. Consequently, the proportion of non-binding samples in TPP-III is higher than in the other two tasks, and is reported in Table 1 for each of the data-sets. It is to be noted that the area under the receiver operating characteristic curve is not affected by the proportion of the two classes, whereas the average precision is interpreted with respect to the proportion of binding pairs present in the respective test set.

**Table 1.** Composition of the Training and Test Sets of the Three Data-Sets.

| Data-set | Set | Pairs | Binding | Non-binding | Ratio | Receptors | Epitopes |
|---|---|---|---|---|---|---|---|
| CROSSTCR | Training | 69,744 | 11,624 | 58,120 | 5.00 | 1,203 | 2,333 |
|  | TPP-I | 10,734 | 1,789 | 8,945 | 5.00 | 1,202 | 2,291 |
|  | TPP-II | 19,584 | 3,264 | 16,320 | 5.00 | 301 | 2,333 |
|  | TPP-III | 3,954 | 659 | 3,295 | 5.00 | 301 | 579 |
| VDJdb | Training | 7,224 | 1,204 | 6,020 | 5.00 | 1,169 | 95 |
|  | TPP-I | 19 | 5 | 14 | 2.80 | 8 | 11 |
|  | TPP-II | 174 | 31 | 143 | 4.61 | 31 | 13 |
|  | TPP-III | 434 | 5 | 429 | 85.80 | 173 | 8 |
| McPAS-TCR | Training | 15,204 | 2,534 | 12,670 | 5.00 | 2,500 | 176 |
|  | TPP-I | 102 | 21 | 81 | 3.86 | 21 | 45 |
|  | TPP-II | 3,518 | 594 | 2,924 | 4.92 | 607 | 87 |
|  | TPP-III | 169 | 18 | 151 | 8.39 | 145 | 14 |

**Table 2.**
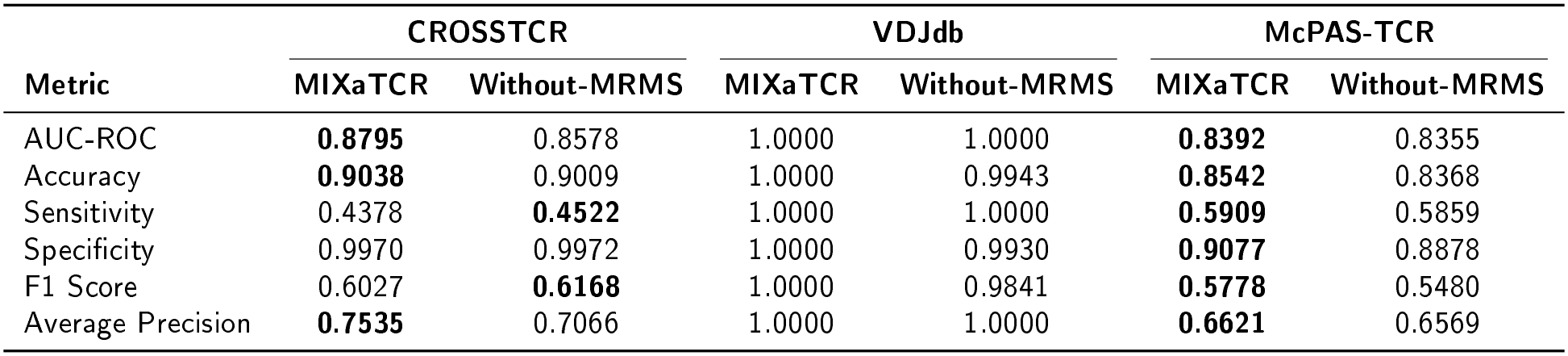
Performance with MRMS model and without MRMS model.

|  | **CROSSTCR** |  | **VDJdb** |  | **McPAS-TCR** |  |
| **Metric** | **MIXaTCR** | **Without-MRMS** | **MIXaTCR** | **Without-MRMS** | **MIXaTCR** | **Without-MRMS** |
|---|---|---|---|---|---|---|
| AUC-ROC | **0.8795** | 0.8578 | 1.0000 | 1.0000 | **0.8392** | 0.8355 |
| Accuracy | **0.9038** | 0.9009 | 1.0000 | 0.9943 | **0.8542** | 0.8368 |
| Sensitivity | 0.4378 | **0.4522** | 1.0000 | 1.0000 | **0.5909** | 0.5859 |
| Specificity | 0.9970 | 0.9972 | 1.0000 | 0.9930 | **0.9077** | 0.8878 |
| F1 Score | 0.6027 | **0.6168** | 1.0000 | 0.9841 | **0.5778** | 0.5480 |
| Average Precision | **0.7535** | 0.7066 | 1.0000 | 1.0000 | **0.6621** | 0.6569 |

**Table 3.**
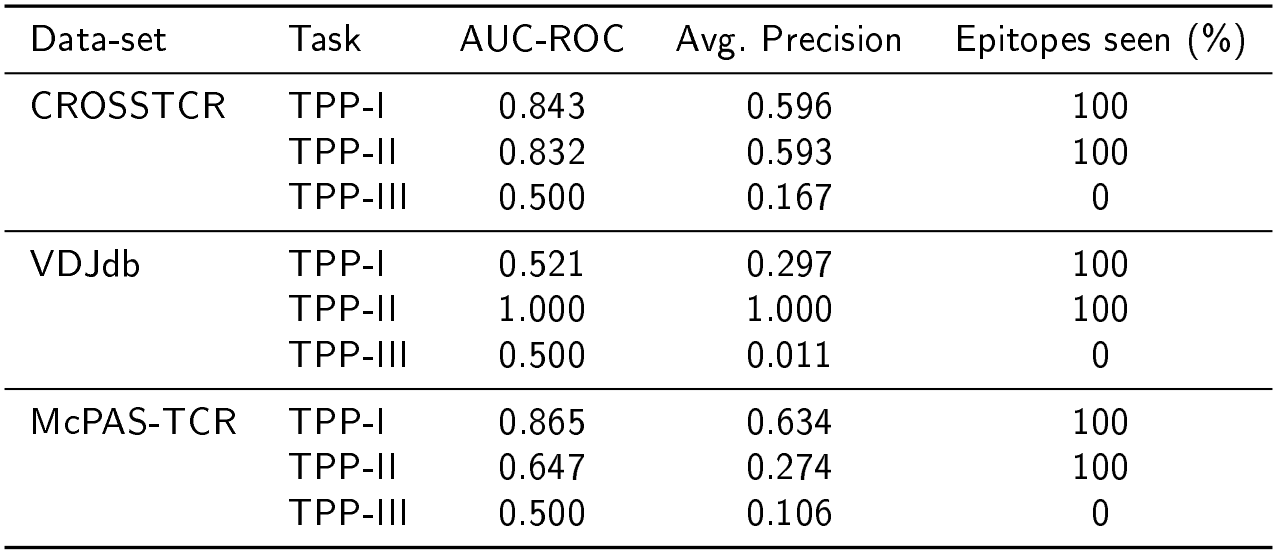
AUC-ROC and average precision attained by the epitope-identity control, along-with the proportion of the epitopes of the test set that are present in the training set.

Prior to the generation of the samples, the binding pairs are made unique with respect to the combination of CDR3*α*, CDR3*β* and epitope. In those cases where the same combination is reported both as binding and as non-binding, the combination is retained as binding. Any combination of the test set that is also present in the training set is removed, so that no pair is shared between the two sets.

#### 3.1.3. Generation of Test Sets

The performance of a binding prediction method depends on the amount of information that is shared between the training set and the test set. Therefore, three test sets are generated from each of the data-sets, which differ with respect to the sequences that are new to the model. Here, the receptor is represented by the combination of the CDR3*α* and CDR3*β* sequences. The three tasks are defined as follows:

1. *TCR-Peptide Pairing I (TPP-I)*: The CDR3*α*, CDR3*β* and epitope sequences of a test pair are individually present in the training set, and the combination of CDR3*α* and CDR3*β* is also present. However, the complete combination of CDR3*α*, CDR3*β* and epitope is not present in the training set. In this task, the receptor as well as the epitope is known to the model and only their pairing is new.
2. *TCR-Peptide Pairing II (TPP-II)*: The CDR3*α*, CDR3*β* and epitope sequences of a test pair are individually present in the training set, whereas the combination of CDR3*α* and CDR3*β* is not present. In this task, a new receptor is formed from the chains that are known to the model.
3. *TCR-Peptide Pairing III (TPP-III)*: None of the CDR3*α*, CDR3*β* and epitope sequences of a test pair is present in the training set. In this task, both the receptor and the epitope are new to the model, and the prediction is therefore made in the absence of any sequence that has been observed during training.

The number of binding and non-binding pairs present in the training set and in each of the test sets, along-with the number of unique receptors and epitopes, is reported in Table 1. The proportion of binding pairs in the training set is 0.167 for all the three data-sets. Whereas, in case of the test sets this proportion varies from 0.012 in TPP-III of the VDJdb data-set to 0.263 in TPP-I of the same data-set, as the number of pairs that satisfy the conditions of a task depends on the composition of the respective data-set. The number of binding pairs available in TPP-I and TPP-III of the VDJdb and McPAS-TCR data-sets is small, and the results obtained on these test sets are interpreted accordingly in Section 4.

### 3.2. Hybrid Residue Encoding

Each residue is encoded as a 26-dimensional vector **x**_*i*_ ∈ ℝ^26^ that concatenates two complementary feature blocks:

1. **One-hot identity block** (ℝ^21^): a 20-way indicator over canonical amino acids, plus one dimension reserved for a padding/unknown token. This block preserves discrete residue identity exactly and prevents information loss from forced numerical projection.
2. **Atchley factor block** [1] (ℝ^5^): five continuous descriptors derived from a multivariate factor analysis of 494 published amino-acid physico-chemical attributes. The factors correspond, in order, to polarity / hydrophobicity, secondary-structure propensity, molecular size and volume, codon composition, and electrostatic charge.

This hybrid scheme is motivated by the observation that one-hot encoding alone forces the network to re-learn the basic biochemical similarities between amino acids (e.g. that leucine and isoleucine are nearly interchangeable, or that lysine and arginine are both positively charged), while purely continuous schemes lose the symbolic specificity that downstream attention layers need to attribute scores to particular residues. The Atchley factors inject a compact, interpretable biochemical prior into the representation. Empirically, they have been shown to improve generalization in TCR repertoire modeling and immunogenicity prediction.

After encoding, the per-residue 26-dimensional vectors are passed through a shared linear projection 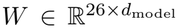 to a model dimension *d*_model_ = 128, and Rotary Position Embedding (RoPE) [34] is applied to the resulting query and key projections. RoPE is preferred over absolute positional embeddings because TCR CDR3 loops differ in length across receptors; the relative-position formulation of RoPE allows the model to attend to the same residue-distance pattern regardless of absolute CDR3 length.

### 3.3. Tri-Path Cross-Attention Architecture and Its Biological Motivation

The TCR-peptide-MHC interface is a *trimolecular* surface: the two CDR3 loops of the heterodimeric TCR and the surface-exposed face of the bound peptide jointly determine recognition. Crystallographic studies have repeatedly shown three structurally distinct sets of contacts: (i) the *α*-*β* chain pairing interface, which constrains the geometry of the combined antigen-binding surface; (ii) the CDR3*α*-peptide contacts, which typically engage the N-terminal half of the bound peptide; and (iii) the CDR3*β*-peptide contacts, which usually dominate the C-terminal half and provide the largest fraction of the binding energy [8]. To respect this geometry, MIXaTCR implements three parallel multi-head cross-attention pathways:

#### 3.3.1. *α-β* Cross-Attention (Intra-TCR Co-Recognition)

Queries come from the projected CDR3α tokens; keys and values come from the projected CDR3β tokens (and symmetrically in the reverse direction). This pathway captures *intra-TCR co-dependencies*: which *α* residues stabilize which *β* residues, and how the two chains co-form the antigen-binding groove. Biologically, this corresponds to the way the Vα/Vβ pairing positions the CDR loops relative to each other before the peptide is engaged.

#### 3.3.2. *α*-Peptide Cross-Attention

Queries come from peptide tokens, keys/values from CDR3α tokens. This pathway models the structurally observed engagement of the *α* chain with (preferentially) the N-terminal half of the peptide. It allows the model to learn, for example, that an aromatic anchor at peptide position 2 is co-recognized by specific CDR3*α* residues.

#### 3.3.3. *β*-Peptide Cross-Attention

Queries come from peptide tokens, keys/values from CDR3β tokens. The *β* chain typically dominates specificity at the C-terminal half of the peptide and contributes the larger share of binding energy. This pathway is therefore expected, on biological grounds, to carry the most discriminative signal—an expectation borne out by the attention magnitudes that are observed at inference.

##### Example: TCR Alpha-Beta Interaction

Consider a simplified TCR with an α chain sequence of 3 residues (e.g., CDR3α: “S-Y-G”) and a β chain sequence of 4 residues (e.g., CDR3β: “A-T-F-N”). Assume *d*_*k*_ = *d*_*v*_ = 4 and a single attention head. The input embeddings are:

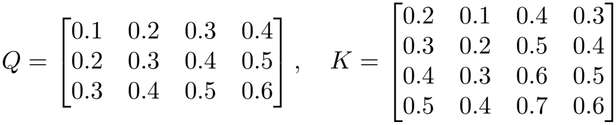

V = K Compute similarity scores:

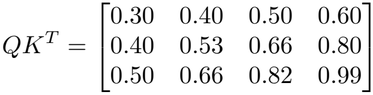

Scale by 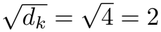:

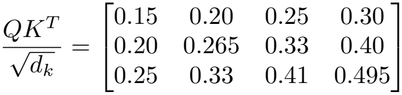

Apply softmax to the first row (for residue “S”):

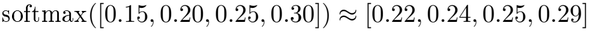

The output for “S” is a weighted sum of *V*, emphasizing *β* chain residues like “N” if it has the highest weight, indicating a key interaction (e.g., in the antigen-binding site).

The three pathways are computed in parallel and their outputs aggregated through a learned weighted-positional fusion (Section 3.4), so that the model can up- or down-weight pathways as a function of the specific TCR-peptide pair being scored. This design contrasts with conventional dual-input architectures that concatenate *α* and *β* chains before cross-attending to the peptide, an operation that collapses the two structurally distinct contact patterns into a single attention map.

### 3.4. Weighted Positional Fusion

Let **Z**^(*αβ*)^, **Z**^(*αp*)^, **Z**^(*βp*)^ denote the three cross-attended output tensors. Each is first reduced to a per-pathway vector by a position-weighted aggregation

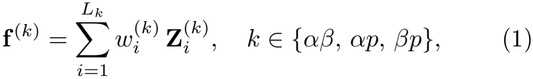

where 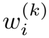 is the MRMS-derived position weight defined below, drawn from the CDR3*α*, CDR3*β*, or peptide weight vector according to which sequence position *i* indexes within pathway *k*. The three pathway vectors are concatenated and passed to a two-layer fusion head with GELU activations and dropout, producing a single binding score *ŷ ∈* [0, 1]:

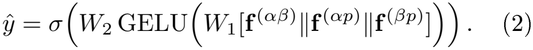

### 3.5. Mutual-Information Based MRMS Position Weighting

A *Maximum Relevance, Minimum Significance* (MRMS) criterion is adopted for assigning a fixed importance weight to every residue position in the input sequences. MRMS is a mutual-information based feature-scoring framework that ranks candidate variables along two complementary axes: their *relevance* to the prediction target - measured as the mutual information between the variable and the class label - and their *significance* relative to the rest of the variable pool - measured as their average mutual information with the other candidates, which acts as a redundancy term. Variables that are simultaneously highly informative about the label and weakly coupled to their peers receive the highest scores. Mutual information is a natural choice in this setting because it is non-parametric and captures both linear and non-linear dependencies that correlation-based scoring would miss; this matters in TCR-peptide recognition, where the binding signal is distributed unevenly across CDR3*α*, CDR3*β*, and peptide positions and where hotspot residues are well known to contribute non-additively.

Rather than using MRMS to select a discrete subset of positions, the criterion is used to convert the relevance-significance trade-off into a continuous, normalised weight *w*_*i*_ ∈ (0, 1] assigned to every position in the CDR3α, CDR3β, and peptide sequences. All statistics are estimated on the training partition only, so no test-set information enters the weights.

For each residue position *i*:

- **Relevance** *R*_*i*_ - the empirical mutual information between the amino acid identity at position *i* and the binary binding label,

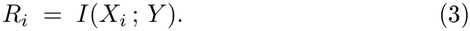
- **Significance** *S*_*i*_ - the redundancy-aware significance, defined as the average mutual information between position *i* and the remaining positions in the same sequence,

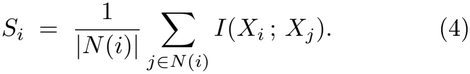

Positions are then assigned a normalised importance weight via a softmax over the MRMS score,

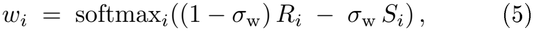

where *σ*_w_ ∈ [0, 1] is a single tunable hyperparameter that interpolates between pure relevance (*σ*_w_ = 0) and pure redundancy avoidance (*σ*_w_ = 1). The resulting weight vector is a property of the training data and is held fixed during model training, not optimised as a parameter; it modulates the positional aggregation in Section 3.4. This decoupling has two practical consequences: *σ*_w_ admits a cheap one-dimensional sweep on the validation fold rather than a joint hyperparameter search, and the weights are immediately interpretable as a data-driven map of which positions carry the most non-redundant binding information across the CDR3*α*, CDR3*β*, and peptide sequences.

### 3.6. Training Protocol

Models were trained under stratified 5-fold cross-validation with ensemble prediction (the five fold-specific models were averaged at inference). The AdamW optimizer [17] has been used with mixed-precision arithmetic, OneCycleLR scheduling [31], a class-balanced binary cross-entropy loss, gradient clipping at norm 1.0, and early stopping on validation AUC. All experiments were run in PyTorch [24]. Hyperparameters not tied to *σ*_w_ (model dimension *d*_model_ = 128, eight attention heads, two cross-attention blocks per pathway, dropout 0.1, peak learning rate 3×10^−4^, batch size 256) were fixed across all experiments.

The final model has been fixed on the basis of the TPP-II task, and the reasons for selecting this task are as follows. First, among the three tasks TPP-II contains the largest number of binding pairs in all the three data-sets, that is, 3,264, 594 and 31 for CROSSTCR, McPAS-TCR and VDJdb, respectively, as against 1,789, 21 and 5 in TPP-I and 659, 18 and 5 in TPP-III. The indices that are computed on TPP-II are consequently the most stable among the three tasks, whereas a task containing of the order of twenty binding pairs would cause the selection to be governed by a small number of decisions. Second, TPP-I is found to be saturated, as every method attains an AUC greater than 0.998 on the CROSSTCR data-set and the differences among them appear in the third decimal place only. A task that does not discriminate between the methods cannot provide a basis for preferring one configuration over another. Third, TPP-III is the only task in which the epitope-identity control is at chance, as reported in Section 4.3, and is therefore retained as an unbiased estimate of the generalization and is not used at any stage of the selection. Fourth, TPP-II corresponds to the setting in which such a method is applied in practice, where a receptor that has not been observed previously is to be evaluated against the epitopes that are already characterized, and the selection of a model with respect to this task is therefore consistent with its intended use.

Accordingly, the value of *σ*_w_ along-with the decision threshold and the stopping epoch have been selected with respect to the average precision attained on TPP-II, and the model that is so obtained has been applied without any further modification to TPP-I and TPP-III. The same protocol has been followed for every existing method that is considered for comparison, so that all the models are fixed on the same task and the comparison remains fair. In case of the VDJdb data-set the TPP-II task is degenerate, as discussed in Section 4.3, and every configuration beyond the first epoch attains an area of 1.000 on it, so that the selection on this task reduces to the earliest epoch at which the task is saturated. In order to confirm that the selection is not governed by this degeneracy, a stratified ten percent part of every training set has been held out, which is used neither for fitting nor for stopping, and the epoch at which this held-out part attains its maximum area has been recorded separately. The two criteria agree for both the variants of ERGO-II, for which the epoch-wise record is available, that is, the first epoch in case of VDJdb and the sixth epoch in case of McPAS-TCR, and the configuration that is obtained on TPP-II has accordingly been retained without modification. It is to be noted that the results that are reported on TPP-II are the results of the task on which the models are selected, whereas those reported on TPP-I and TPP-III are obtained on the tasks which have not been used at any stage of the selection.

Figure 1 illustrates the model architecture used in this study for TCR-peptide binding identification.

**Figure 1:**
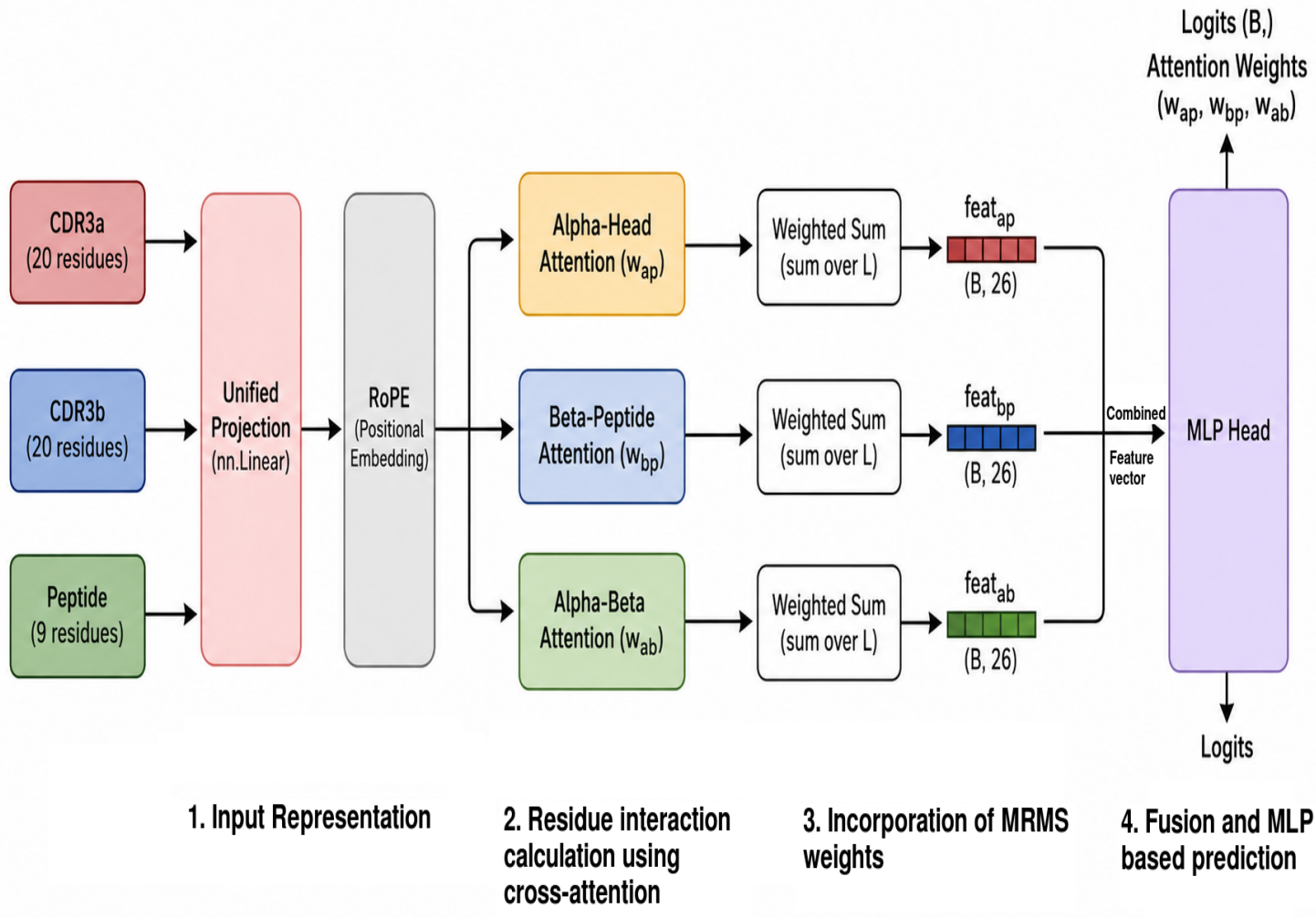
Schematic representation of the proposed model architecture for TCR-peptide binding identification.

**Figure 2:**
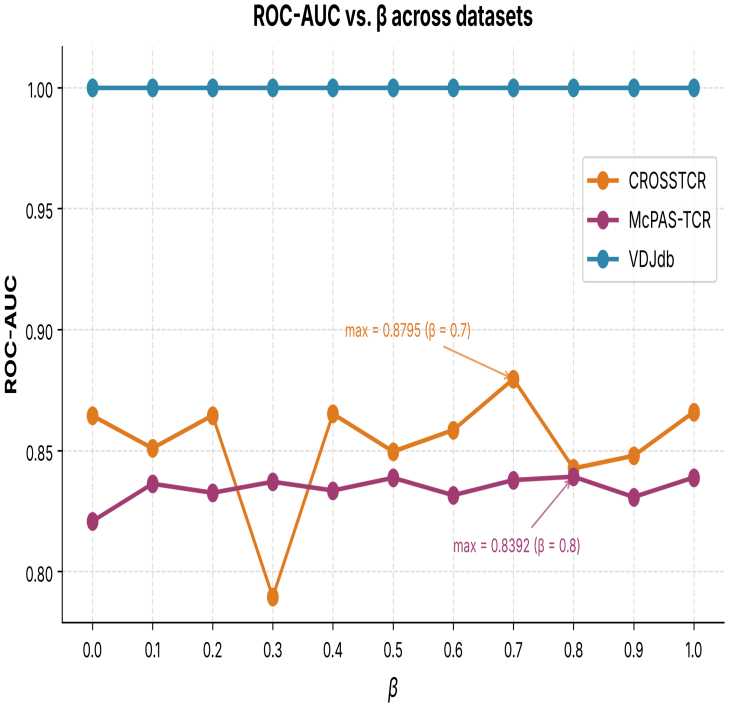
Variation of AUC for different values of threshold *σ*_w_ on both data sets.

### 3.7. Methods Used for Comparison

The performance of the proposed approach is compared with that of three existing sequence-based methods, namely NetTCR-2.0 [12], Cross-TCR Interpreter [13] and ERGO-II [32, 33]. The last of these is evaluated with both of its published encoders, that is, the autoencoder based encoder and the LSTM based encoder, which are denoted in the sequel as ERGO-II (AE) and ERGO-II (LSTM), respectively. Every method has been re-trained on the same training set that is used for the proposed approach and has been evaluated on the same three test sets of every data-set. All the models therefore receive identical inputs, and the differences that are reported in Section 4 are attributable to the architecture alone.

In case of ERGO-II, the implementation that is provided by its authors has been used without any modification to the architecture. As the data-sets of the present study carry only the CDR3*α*, the CDR3*β* and the epitope sequences, the model has been run with the α chain enabled and with the V and J gene segments, the MHC allele and the T-cell type disabled. The remaining hyperparameters follow the configuration that is published for the McPAS-TCR data-set, that is, an LSTM dimension of 500, an encoding dimension of 100, an amino acid embedding dimension of 10, a dropout of 0.1, a learning rate of 1 × 10^−3^, a weight decay of 1 × 10^−5^ and a batch size of 128, along-with the Adam optimizer. As ERGO-II reports an improvement when the gene segments and the MHC allele are supplied, the values that are reported here are to be read as a lower bound on what this method attains in the presence of such annotation.

It is further to be noted that the sampling scheme of ERGO-II upweights the binding pairs by a factor of five during the training. As the data-sets of the present study are constructed at a ratio of one binding pair to five non-binding pairs, the effective prior under which this method is trained is balanced, whereas the proportion of the binding pairs in the data is 0.167. The output of the model is accordingly calibrated to the balanced prior, and a fixed decision threshold of 0.50 therefore over-predicts the binding pairs in case of this method. The indices that depend on the threshold, namely accuracy, sensitivity, specificity and the F1-score, are affected by this property, whereas AUC-ROC and average precision, which are computed over the entire range of the thresholds, are not. The threshold of 0.50 is retained for all the methods for the sake of uniformity, and for this reason the comparison is drawn primarily with respect to AUC-ROC and average precision.

### 3.8. Quantitative Measures

The following quantitative indices are used to evaluate the performance of different TCR-peptide prediction methods.

#### 3.8.1. Area Under the Curve (AUC)

The Area Under the Curve (AUC) is a widely used metric to evaluate the performance of a binary classification model. Specifically, it measures the area under the Receiver Operating Characteristic (ROC) curve, which plots the True Positive Rate (TPR) against the False Positive Rate (FPR) at various classification thresholds. The AUC provides a single scalar value summarizing the overall ability of the model to discriminate between positive and negative classes. An AUC of 1 indicates perfect classification, while an AUC of 0.5 suggests a model with no discriminative power, equivalent to random guessing. Mathematically, the AUC can be interpreted as the probability that a randomly chosen positive instance is ranked higher than a randomly chosen negative instance. For a set of *n* ranked instances, where *n*_+_ are positive and *n*_−_ are negative, the AUC can be estimated using the Wilcoxon-Mann-Whitney statistic:

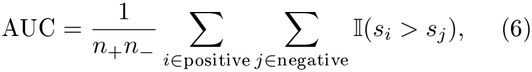

where *s*_*i*_ and *s*_*j*_ are the scores assigned by the classifier to the positive instance *i* and negative instance *j*, respectively, and I(*s*_*i*_ > *s*_*j*_) is an indicator function that equals 1 if *s*_*i*_ > *s*_*j*_ and 0 otherwise.

#### 3.8.2. Accuracy

Accuracy is a metric utilized for evaluating the performance of a classification model that measures the proportion of correctly classified instances out of the total number of cases. Specifically, Accuracy quantifies the ratio of correct predictions, including both positive and negative classes, to all predictions made. Accuracy can be misleading for imbalanced datasets, where the majority class may disproportionately influence the metric. The formula for Accuracy is given by:

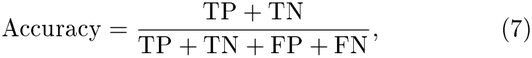

where TP denotes true positives (correctly predicted positive instances), TN denotes true negatives (correctly predicted negative instances), FP denotes false positives (incorrectly predicted positive instances), and FN denotes false negatives (incorrectly predicted negative instances).

#### 3.8.3. Sensitivity and Specificity

Sensitivity and Specificity are key metrics used to assess the performance of a binary classification model.

They provide complementary insights into the model’s ability to correctly classify positive and negative instances, particularly in cases where class imbalance or differing error costs are important considerations.

**Sensitivity**, also referred to as the True Positive Rate or Recall, quantifies the proportion of actual positive instances correctly identified by the model. It measures the model’s effectiveness in detecting positive cases. The formula for Sensitivity is:

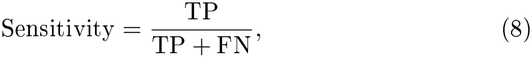

where TP represents the number of true positives (correctly predicted positive instances) and FN denotes the number of false negatives (positive instances incorrectly predicted as negative).

**Specificity**, also known as the True Negative Rate, quantifies the proportion of actual negative instances correctly identified by the model. It reflects the model’s ability to avoid false positives. The formula for Specificity is:

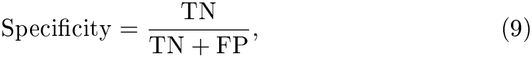

where TN represents the number of true negatives (correctly predicted negative instances) and FP denotes the number of false positives (negative instances incorrectly predicted as positive). These metrics together offer a comprehensive evaluation of a model’s performance, complementing other metrics such as Accuracy and the Area Under the Curve (AUC).

#### 3.8.4. Average Precision (AP)

The Average Precision (AP) is defined as:

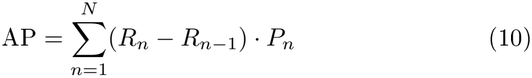

where:

- *R*_*n*_ is the recall at the *n*-th threshold,
- *P*_*n*_ is the precision at the *n*-th threshold,
- *N* is the number of thresholds or steps in the precision-recall curve.

#### 3.8.5. DeLong’s Test

The area under the curve that is attained by two methods on the same test set cannot be compared directly, as the two values are computed on identical samples and are therefore correlated. DeLong’s test [4] is a non-parametric test which accounts for this correlation. For a test set containing *m* binding pairs and *n* non-binding pairs, the area under the curve of a method is expressed as the Mann-Whitney statistic

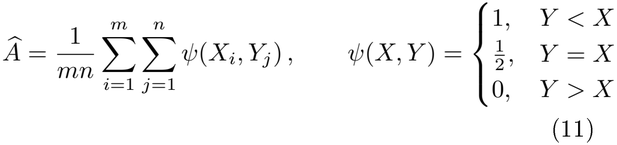

where *X*_*i*_ and *Y*_*j*_ denote the scores that are assigned by the method to the *i*th binding pair and the *j*th non-binding pair, respectively. For every pair a structural component is defined for the binding and the non-binding samples, that is, 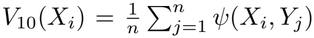 and 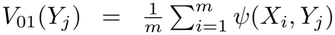, from which the covariance matrices **S**_10_ and **S**_01_ of the components of the two methods are estimated. The covariance of the two estimates is then obtained as

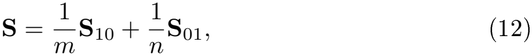

and the difference between the two areas is tested through the statistic

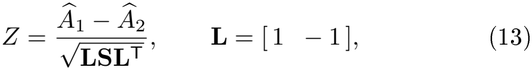

which follows a standard normal distribution under the null hypothesis that the two areas are equal. In this study the test has been applied to every pair consisting of the proposed approach and an existing method, and as two such comparisons are performed on each test set, the *p*-values have been corrected by the Holm procedure along with the test, in order to control the family-wise error rate. A corrected *p*-value below 0.05 is considered significant.

It is to be noted that DeLong’s test is a paired test, whereas the confidence intervals that are reported in Section 4 are computed separately for each method and are therefore marginal in nature. A comparison based on the overlap of two marginal intervals ignores the correlation between the two sets of scores and is consequently conservative, so that a difference may be significant under DeLong’s test even where the intervals overlap. Both the criteria are reported in this study, and the cases in which they differ are discussed in Section 4.8.

### 3.9. Structural and Molecular-Dynamics-Based Validation of Attention-Derived Contacts

#### 3.9.1. Study Design and Structural Systems

To evaluate whether residue-pair attention weights from the MIXaTCR model identify physically plausible TCR-peptide interaction regions, a two-layer structural validation was designed using a PDB-resolved benchmark system system. The PDB-resolved 3PWP TCR-pMHC complex (CDR3α: CAVTTDSWGKLQF; CDR3β: CASRPGLAGGRPEQYF; peptide: LGYGFVNYI) was used as a retrospective crystallographic ground truth and was subjected to molecular dynamics (MD) simulation. Four additional PDB-resolved benchmark systems (1OGA, 3QDG, 4Z7W, 5TEZ) were analyzed as supplementary validation cases. In this system, the TCRα-peptide and TCRβ-peptide attention pathways were compared with MD-derived contact evidence; the TCR*α*-TCR*β* pathway was retained for intra-receptor co-recognition visualization but was not compared directly with structural contacts.

For 3PWP, residue labels follow PDB/MD numbering with unresolved CDR3 positions omitted from displayed axes, ensuring that the attention heatmap axes and the MD contact-frequency axes are directly comparable.

#### 3.9.2. Extraction of Attention-Derived Residue Pairs

For each TCR-peptide sample, the trained MIXaTCR model provides cross-attention maps for the TCRα-peptide, TCRβ-peptide, and TCRα-TCRβ pathways. Structural validation against peptide contacts focused on the two peptide-facing pathways. The attention-derived set of candidate contact pairs was defined as:

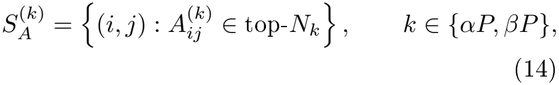

where *k* ∈ {*αP, βP*} indexes the cross-attention matrix (TCRα-peptide or TCRβ-peptide), 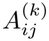 is the attention weight between TCR residue *i* and peptide residue *j* in cross-attention matrix *k*, and 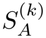 is the resulting set of attention-highlighted residue pairs used for structural validation. For 3PWP, the top nine attention pairs per chain were retained (*N* = 9).

#### 3.9.3. PDB-derived structural contact reference

For the PDB-resolved systems, crystallographic TCR-peptide contacts served as the structural ground truth. For every TCR residue *i* and peptide residue *j*, the minimum heavy-atom (non-hydrogen) distance between the two residues was computed as

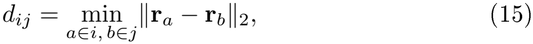

where *i* denotes a TCR CDR3 residue, *j* denotes a peptide residue, and *a* and *b* are non-hydrogen (heavy) atoms belonging to residues *i* and *j* respectively, **r**_*a*_ and **r**_*b*_ are their three-dimensional Cartesian coordinate vectors (in Ångströms) read from the PDB structure file or MD trajectory frame, and ‖·‖_2_ denotes the Euclidean norm. A contact was assigned when *d*_*ij*_ ≤ 4.5 Å (strict cutoff), which corresponds to direct heavy-atom interaction. An extended threshold of *d*_*ij*_ ≤ 8.0 Å was additionally evaluated to capture near-interface residues within the broader interaction shell around the binding interface.

#### 3.9.4. Molecular Dynamics Simulation Protocol and Stability Assessment

Each TCR-pMHC complex was evaluated using a 50 ns production molecular dynamics (MD) trajectory generated with GROMACS. Protein topologies were prepared using a CHARMM36-family force field, and the systems were solvated in explicit TIP3P water under periodic boundary conditions. After energy minimization, restrained NVT and NPT equilibration steps were performed before the production run. Global structural stability was assessed using backbone root-mean-square deviation (RMSD), radius of gyration (*R*_*g*_), and C*α* root-mean-square fluctuation (RMSF). RMSD and *R*_*g*_ were used to evaluate overall complex stability and compactness, whereas RMSF was used to assess local flexibility across the MHC, peptide, TCR*α*, and TCR*β* components. The resulting trajectories were subsequently used for TCR-peptide contact-frequency analysis and attention-MD overlap assessment.

#### 3.9.5. MD-Derived TCR-Peptide Contact Frequency and Temporal Persistence

MD-derived contacts were computed frame-by-frame, separately for the TCR*α*-peptide and TCR*β*-peptide pathways, using the same strict 4.5 Å heavy-atom distance criterion. A binary contact variable was assigned at each trajectory frame *t* for pathway *k* ∈ {*αP, βP*}:

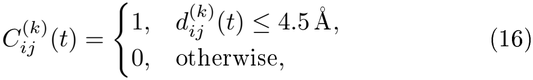

where *i* denotes a TCR CDR3 residue, *j* denotes a peptide residue, *t* is the trajectory frame index, *k* indexes the TCR*α*-peptide or TCR*β*-peptide pathway, and 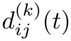 is the minimum heavy-atom distance between residues *i* and *j* at frame *t* in pathway *k*, computed as defined in Equation (15). 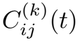 is thus a binary indicator that takes the value 1 when residues *i* and *j* are in contact at frame *t* in pathway *k*, and 0 otherwise.

The contact frequency over the full trajectory of length *T* was calculated as

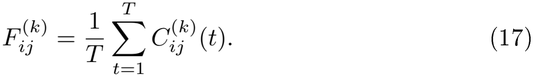

where *T* is the total number of analyzed trajectory frames, 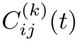 is the binary contact indicator at frame *t* as defined in Equation (16), and 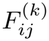 is the resulting contact frequency. 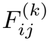 represents the fraction of trajectory frames in which TCR CDR3 residue *i* and peptide residue *j* satisfy the 4.5 Å heavy-atom contact criterion in pathway *k*. A value of 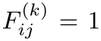 indicates a contact present in every analyzed frame; 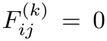 indicates the residue pair was never in contact during the trajectory. Contact-frequency matrices 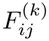 were thus obtained separately for the TCR*α*-peptide and TCR*β*-peptide residue pairs. For temporal-persistence analysis, 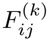 was additionally computed within non-overlapping 5 ns windows over the 50 ns trajectory, yielding ten sub-trajectory contact-frequency values per residue pair.

An MD persistence score summarizing temporal contact support across the top ten persistent CDR3-peptide contact pairs was defined as:

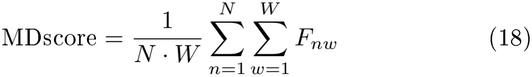

where *N* is the number of selected top-persistent CDR3-peptide contact pairs (*N* = 10 in this study), *W* is the number of non-overlapping time windows into which the trajectory is divided (*W* = 10 for a 50 ns trajectory with 5 ns bins), and *F*_*nw*_ denotes the windowed contact frequency 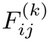 (Equation 17), computed within time window *w* rather than over the full trajectory, for the *n*-th selected top-persistent contact pair (which corresponds to a specific residue pair (*i, j*) in a specific pathway *k*), as defined in Equation (17) within that window. The MDscore therefore represents the mean contact frequency of the top-*N* CDR3-peptide contacts averaged across all time windows, and ranges from 0 to 1. A score near 1 indicates that the selected contact network is consistently maintained throughout the trajectory; a lower score reflects greater temporal variability or intermittency of CDR3-peptide contacts. In this study, MDscore = 0.720 for the 3PWP benchmark complex and MDscore This score serves as an MD-derived measure of CDR3 interface persistence and should not be interpreted as a binding probability.

#### 3.9.6. CDR3-Restricted Attention-MD Overlap Metrics

Because MIXaTCR operates exclusively on CDR3 sequences, precision and recall were calculated within the CDR3-defined search space only. Non-CDR3 MD contacts were excluded from the denominator of the recall calculation because they fall outside the region evaluated by the attention model. Let *S*_*A*_ denote the set of attention-highlighted CDR3-peptide residue pairs and *S*_*C*_ denote the set of MD-supported CDR3-peptide contacts. Precision and recall were defined as:

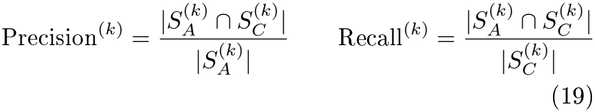

where *k* ∈ {*αP, βP*} indexes the cross-attention matrix (TCR*α*-peptide or TCR*β*-peptide), 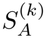 is the set of attention-highlighted CDR3-peptide residue pairs in cross-attention matrix *k* as defined in Equation (14), and 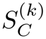 is the set of MD-supported CDR3-peptide contact pairs in the same pathway, defined as:

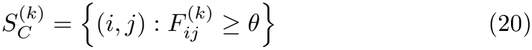

where 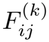 is the contact frequency from Equation (17) and *θ* is the contact-frequency threshold. The primary analysis used *θ* = 0 (permissive: any contact observed during the trajectory); a sensitivity analysis used *θ* = 0.30 (recurrent contacts only). The operator |·| denotes set cardinality. Precision quantifies the fraction of attention-highlighted CDR3-peptide pairs that are supported by MD contacts; recall quantifies the fraction of MD-supported contacts that are recovered by the attention model. Both metrics were computed at two levels of stringency: exact residue-pair overlap, requiring the same TCR residue *i* and peptide residue *j* in both 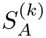 and 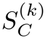 and peptide-position overlap, which collapses both sets onto the peptide residue index *j* only, testing whether attention and MD agree on which peptide positions are contacted regardless of the exact TCR residue involved.

Two levels of overlap were reported. Exact residue-pair overlap required the same TCR residue *i* and peptide residue *j* to be present in both 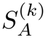 and 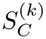. Peptide-position overlap collapsed the residue-pair sets onto peptide positions, testing whether attention and MD identified the same peptide-contact region even when the exact TCR residue differed. The primary analysis used the permissive MD definition contact_frequency > 0. A sensitivity analysis used a recurrent-contact threshold of contact_frequency ≥ 0.30.

Peptide-position overlap was additionally quantified by projecting MD-supported contacts onto the peptide sequence:

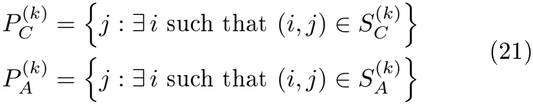

and peptide-position precision:

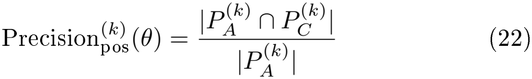

For peptide-position overlap, MD-supported contacts were projected onto the peptide sequence. For each cross-attention matrix *k*, 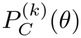 denotes the set of peptide positions with at least one MD-supported CDR3 contact at threshold *θ*, and 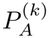 denotes the set of peptide positions with at least one attention-highlighted CDR3 contact. Peptide-position precision is then defined as 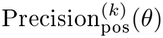, i.e., the fraction of attention-highlighted peptide positions that are also contacted in MD. The primary analysis used the permissive MD threshold *θ* = 0 (contact_frequency > 0), and a recurrent-contact sensitivity analysis used *θ* = 0.30.

Attention heatmaps and MD contact-frequency heatmaps were displayed using matched axis conventions (peptide residues on the *x*-axis; TCR*α* or TCR*β* residues on the *y*-axis) to enable direct visual comparison. All visualization was performed using Python (matplotlib/seaborn). Statistical analyses were performed in Python.

## 4. Results

The performance of the proposed approach is compared with that of three published methods, namely NetTCR-2.0 [12], Cross-TCR Interpreter [13] and ERGO-II [32, 33], the last of which is evaluated with both of its encoders and therefore contributes two models to the comparison. All the four existing models have been re-trained on the same training set that is used for the proposed approach, and have been evaluated on the same three test sets of every data-set, as described in Section 3.7. All the five models therefore receive identical inputs, and the differences that are reported below are attributable to the architecture alone.

For every index, the 95% confidence interval has been obtained from 2000 stratified bootstrap replicates, in which the binding and the non-binding pairs are resampled separately so that the proportion of the two classes is preserved in each replicate. A difference between two methods is reported only in those cases where the corresponding confidence intervals do not overlap. Accordingly, in the tables of this section a result is boldfaced only when its confidence interval does not overlap with that of any of the other four models.

As described in Section 3, the final model of every data-set has been fixed on the basis of the TPP-II task for all the five models. The results that are reported on TPP-II are therefore to be read as the results of the task on which the models are selected, whereas TPP-I and TPP-III have not been used at any stage of the selection and provide an unbiased estimate of the performance.

### 4.1. Optimum value of *σ*_w_ to enhance the performance of MIXaTCR

The parameter *σ*_w_ regulates the relative importance of the significance of a feature with respect to the already-selected features, in relation to its relevance to the output class, within the mutual information based MRMS framework. When *σ*_w_ is set to zero, only the importance of each feature to the output class is taken into account during the selection. As the value of *σ*_w_ increases, the selection measure is augmented by a quantity that is proportional to the total significance of the feature concerning those that are already selected. The use of a non-zero value of *σ*_w_ is therefore considered essential for achieving improved results.

In Figure 2, the effect of varying *σ*_w_ on the performance of the proposed approach is illustrated by depicting the AUC values that correspond to the different values of *σ*_w_. From the figure it is seen that the optimum value of *σ*_w_ is 0.5 for the McPAS-TCR data-set and 0.6 for the VDJdb data-set. The same value is used for all the three tasks of the respective data-set.

### 4.2. Effectiveness of MRMS criterion

To demonstrate the importance of incorporating the mutual information-based Maximum Relevance Minimum Significance (MRMS) criterion within the cross-attention architecture, a comparative analysis has been carried out against a baseline cross-attention model that does not utilize the MRMS-based scoring. This comparison was designed to isolate and evaluate the specific contribution of the MRMS weighting mechanism to the overall model performance.

A detailed summary of the experimental results for the CROSSTCR, VDJdb and McPAS-TCR data-sets is provided in Table 2. These results have been assessed with respect to the standard performance indices, namely AUC-ROC, accuracy, sensitivity, specificity, the F1-score and average precision, and are reported for the TPP-II task of every data-set. The evaluation of the table indicates that the model equipped with the mutual information based MRMS scores outperforms the baseline on all the six indices in case of the McPAS-TCR data-set and on three of the six, namely AUC-ROC, accuracy and average precision, in case of the CROSSTCR data-set. In case of the VDJdb data-set the task is degenerate, as discussed in Section 4.3, and the two models are either equal or differ in the third decimal place only, so that this data-set does not discriminate between them. It is also seen that in case of the CROSSTCR data-set the baseline attains a marginally higher sensitivity and F1-score, whereas the ordering with respect to AUC-ROC and average precision, which do not depend on the decision threshold, is in favour of the MRMS based model throughout.

The improvement suggests that MRMS-based weighting effectively enhances the model’s ability to focus on biologically informative amino acid positions, leading to more robust and generalizable TCR-peptide interaction predictions. The performance gains observed reinforce the utility of integrating domain-relevant feature selection techniques into attention-based deep learning architectures for immunological sequence analysis.

### 4.3. Epitope-Identity Control

The performance that is attained in a task depends on the amount of information that is shared between the training set and the test set. In particular, if the epitopes of a test set are also present in the training set, then a part of the label information can be recovered from the identity of the epitope alone, without using any information of the receptor. In order to quantify this effect, an epitope-identity control has been constructed in which every pair of a test set is scored only by the proportion of the binding pairs of its epitope in the training set, and the receptor is discarded completely. The values that are attained by this control are reported in Table 3.

From Table 3 it is seen that in case of TPP-I and TPP-II all the epitopes of the test set are present in the training set, and the control attains an AUC of 0.843 and 0.832 for the CROSSTCR data-set and 0.865 and 0.647 for the McPAS-TCR data-set. Whereas, in case of TPP-III none of the epitopes of the test set is present in the training set, and the control attains an AUC of 0.500 for all the three data-sets. TPP-III is therefore the only task in which the performance of a method cannot be attributed to the identity of the epitope, and is treated in this study as the primary test of generalization. It is also seen that the TPP-II task of the VDJdb data-set is degenerate, as all the binding pairs of this task share a single epitope and the control itself attains an AUC of 1.000. The results of this task are therefore not boldfaced and are excluded from the comparative analysis. It is also seen that in case of TPP-I of the VDJdb data-set the control attains an AUC of 0.521 only, that is, close to chance, although all the epitopes of this test set are present in the training set, as the binding pairs of this task are distributed over eleven epitopes and the proportion of the binding pairs does not vary appreciably across them.

### 4.4. Performance on CROSSTCR

Comparative analysis of the five models on the CROSSTCR data-set is presented in Table 4. From the table it is seen that the proposed approach outperformed all the four existing models with respect to both AUC-ROC and average precision in TPP-II and TPP-III, and that its confidence interval does not overlap with that of any of them in these comparisons. In case of TPP-II, the AUC attained by the proposed approach is 0.880 (0.872, 0.887), whereas that of NetTCR-2.0 and Cross-TCR Interpreter is 0.754 (0.744, 0.766) and 0.728 (0.716, 0.740), respectively. The two variants of ERGO-II are the closest competitors in this task, attaining 0.834 (0.826, 0.842) and 0.840 (0.834, 0.847), respectively, which is appreciably higher than the values attained by the other two existing methods but is still lower than that attained by the proposed approach. Similarly, in case of TPP-III the proposed approach attains an AUC of 0.826 (0.808, 0.842), whereas NetTCR-2.0, Cross-TCR Interpreter, ERGO-II (AE) and ERGO-II (LSTM) attain 0.691 (0.668, 0.715), 0.669 (0.643, 0.695), 0.774 (0.754, 0.794) and 0.765 (0.747, 0.783), respectively. The same ordering is obtained with respect to average precision, where the proposed approach attains 0.754 (0.742, 0.766) in TPP-II and 0.635 (0.604, 0.665) in TPP-III, against 0.602, 0.595, 0.676 and 0.643 attained by the four existing models in the former task and 0.490, 0.473, 0.546 and 0.492 attained by them in the latter task.

**Table 4.** Performance on the CROSSTCR data-set. For every index the estimate is reported along-with the 95% confidence interval. The best result per row is **boldfaced** only in those cases where its confidence interval does not overlap with that of any of the other models. The accuracy, the sensitivity, the specificity and the F1-score are computed at a fixed decision threshold of 0.50, and are therefore affected by the calibration of a method, as discussed in Section 3.7; a specificity of 1.0000 along-with a sensitivity of 0.0000 indicates that no pair of the test set is predicted as binding. CTI = Cross-TCR Interpreter, AE = autoencoder, LSTM = long short-term memory.

| Task | Index | MIXaTCR | NetTCR-2.0 | CTI | ERGO-II (AE) | ERGO-II (LSTM) |
|---|---|---|---|---|---|---|
| TPP-I | AUC-ROC | 0.9997 [0.9995, 0.9999] | 0.9995 [0.9992, 0.9998] | 0.9997 [0.9996, 0.9998] | 0.9986 [0.9982, 0.9990] | 0.9985 [0.9980, 0.9989] |
|  | Avg. Precision | 0.9988 [0.9981, 0.9994] | 0.9981 [0.9971, 0.9989] | 0.9985 [0.9979, 0.9991] | 0.9925 [0.9898, 0.9949] | 0.9900 [0.9823, 0.9945] |
|  | Accuracy | 0.9962 [0.9950, 0.9973] | 0.9949 [0.9935, 0.9962] | 0.9947 [0.9932, 0.9960] | 0.9834 [0.9810, 0.9857] | 0.9846 [0.9824, 0.9869] |
|  | Sensitivity | 0.9911 [0.9866, 0.9950] | 0.9911 [0.9866, 0.9950] | 0.9927 [0.9883, 0.9966] | 0.9899 [0.9852, 0.9943] | 0.9888 [0.9837, 0.9934] |
|  | Specificity | 0.9972 [0.9961, 0.9982] | 0.9956 [0.9942, 0.9970] | 0.9951 [0.9935, 0.9964] | 0.9821 [0.9793, 0.9848] | 0.9838 [0.9811, 0.9862] |
|  | F1-Score | 0.9886 [0.9849, 0.9919] | 0.9847 [0.9806, 0.9886] | 0.9842 [0.9798, 0.9881] | 0.9522 [0.9450, 0.9586] | 0.9554 [0.9487, 0.9618] |
| TPP-II | AUC-ROC | **0.8795 [0.8722, 0.8866]** | 0.7544 [0.7440, 0.7655] | 0.7275 [0.7158, 0.7396] | 0.8339 [0.8255, 0.8421] | 0.8404 [0.8335, 0.8474] |
|  | Avg. Precision | **0.7535 [0.7416, 0.7656]** | 0.6020 [0.5877, 0.6168] | 0.5949 [0.5800, 0.6105] | 0.6762 [0.6614, 0.6909] | 0.6430 [0.6287, 0.6571] |
|  | Accuracy | 0.9038 [0.9008, 0.9067] | 0.8903 [0.8873, 0.8931] | 0.8928 [0.8900, 0.8958] | 0.9039 [0.8999, 0.9078] | 0.8916 [0.8874, 0.8959] |
|  | Sensitivity | 0.4378 [0.4206, 0.4550] | 0.3612 [0.3447, 0.3771] | 0.3793 [0.3627, 0.3968] | **0.4776 [0.4619, 0.4946]** | 0.4360 [0.4203, 0.4540] |
|  | Specificity | 0.9970 [0.9961, 0.9978] | 0.9961 [0.9951, 0.9970] | 0.9955 [0.9944, 0.9966] | 0.9891 [0.9875, 0.9907] | 0.9827 [0.9809, 0.9846] |
|  | F1-Score | 0.6027 [0.5859, 0.6189] | 0.5232 [0.5049, 0.5402] | 0.5412 [0.5237, 0.5595] | 0.6235 [0.6086, 0.6392] | 0.5728 [0.5576, 0.5892] |
| TPP-III | AUC-ROC | **0.8257 [0.8077, 0.8419]** | 0.6911 [0.6679, 0.7154] | 0.6687 [0.6427, 0.6947] | 0.7738 [0.7538, 0.7937] | 0.7646 [0.7468, 0.7827] |
|  | Avg. Precision | **0.6348 [0.6036, 0.6648]** | 0.4900 [0.4577, 0.5234] | 0.4726 [0.4371, 0.5058] | 0.5462 [0.5111, 0.5815] | 0.4917 [0.4571, 0.5258] |
|  | Accuracy | 0.8794 [0.8738, 0.8852] | 0.8644 [0.8591, 0.8698] | 0.8672 [0.8619, 0.8723] | 0.8730 [0.8624, 0.8834] | 0.8660 [0.8553, 0.8766] |
|  | Sensitivity | 0.2792 [0.2458, 0.3141] | 0.2003 [0.1700, 0.2307] | 0.2124 [0.1806, 0.2443] | 0.3338 [0.2973, 0.3703] | 0.2762 [0.2422, 0.3085] |
|  | Specificity | 0.9994 [0.9985, 1.0000] | 0.9973 [0.9954, 0.9988] | 0.9982 [0.9967, 0.9994] | 0.9809 [0.9761, 0.9854] | 0.9839 [0.9796, 0.9882] |
|  | F1-Score | 0.4355 [0.3946, 0.4759] | 0.3300 [0.2872, 0.3703] | 0.3478 [0.3047, 0.3888] | 0.4671 [0.4268, 0.5066] | 0.4072 [0.3666, 0.4457] |

In case of TPP-I, all the five models attain an AUC greater than 0.998 and the ordering among them is decided in the third decimal place, so that the task does not discriminate between them in any practically meaningful sense. This is consistent with the value of the epitope-identity control of this task, which is itself 0.843, as a task in which the greater part of the performance is attainable without the receptor cannot separate the models.

It is further seen that the improvement attained by the proposed approach is not a consequence of the identity of the epitope. In case of TPP-II, NetTCR-2.0 and Cross-TCR Interpreter attain an AUC which is lower than that of the epitope-identity control, that is, 0.754 and 0.728 against 0.832, which indicates that no information beyond the epitope is being utilized by them. The two variants of ERGO-II exceed the control marginally, by 0.002 and 0.008, respectively. Whereas, the proposed approach attains an AUC of 0.880 and exceeds the control by 0.048. In case of TPP-III, where the control is at chance, the improvement attained over the control by the proposed approach is 0.326, whereas that attained by NetTCR-2.0, Cross-TCR Interpreter, ERGO-II (AE) and ERGO-II (LSTM) is 0.191, 0.169, 0.274 and 0.265, respectively.

### 4.5 Performance on VDJdb

The results obtained on the VDJdb data-set are reported in Table 5. In case of TPP-I the proposed approach attains the highest AUC of 0.871 (0.571, 1.000), against 0.586 (0.329, 0.814) attained by NetTCR-2.0, 0.800 (0.543, 1.000) attained by Cross-TCR Interpreter, 0.457 (0.102, 0.833) attained by ERGO-II (AE) and 0.771 (0.440, 1.000) attained by ERGO-II (LSTM), and it attains the highest average precision as well. However, only 5 binding pairs are present in this test set, and the confidence intervals are correspondingly wide and overlap with one another. In case of TPP-III the proposed approach again attains the highest AUC of 0.747 (0.516, 0.905), against 0.504 (0.336, 0.736), 0.634 (0.491, 0.787), 0.563 (0.357, 0.739) and 0.484 (0.230, 0.769) attained by the four existing models, respectively, and the average precision attained by it, that is, 0.038, is likewise the highest among the five models. The confidence intervals of this task also overlap, as only 5 binding pairs satisfy the condition of the task. These results are therefore reported as consistent in direction, but they are not significant at 95 percent of the confidence interval. As noted in Section 4.3, the TPP-II task of this data-set is degenerate and all the five models attain a value of 1.000 for every index.

**Table 5.**
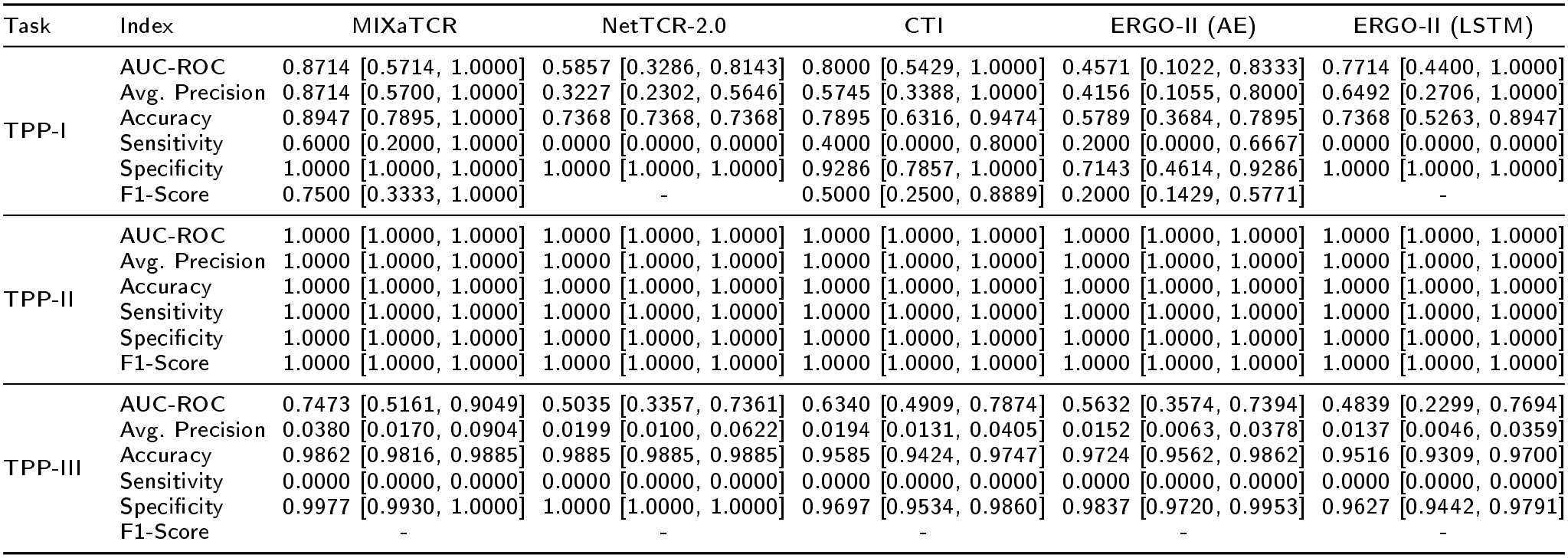
Performance on the VDJdb data-set. For every index the estimate is reported along-with the 95% confidence interval. The best result per row is **boldfaced** only in those cases where its confidence interval does not overlap with that of any of the other models. The accuracy, the sensitivity, the specificity and the F1-score are computed at a fixed decision threshold of 0.50, and are therefore affected by the calibration of a method, as discussed in Section 3.7; a specificity of 1.0000 along-with a sensitivity of 0.0000 indicates that no pair of the test set is predicted as binding. CTI = Cross-TCR Interpreter, AE = autoencoder, LSTM = long short-term memory.

It is to be noted that the epitope-identity control of TPP-I of this data-set is 0.521, which is close to chance, unlike the corresponding tasks of the other two data-sets. The AUC of 0.871 that is attained by the proposed approach in this task is therefore obtained in the absence of the epitope-identity shortcut, although the small number of binding pairs does not permit a statistical claim. It is also to be noted that in TPP-III of this data-set the sensitivity of every model is 0.000 at the threshold of 0.50, as the proportion of the binding pairs in this test set is 0.012 only, and the F1-score is consequently undefined for all of them.

### 4.6. Performance on McPAS-TCR

The results obtained on the McPAS-TCR data-set are reported in Table 6. In case of TPP-II the proposed approach attains the highest AUC of 0.839 (0.820, 0.857). It outperformed NetTCR-2.0, which attains 0.779 (0.756, 0.803), along-with both the variants of ERGO-II, which attain 0.718 (0.696, 0.740) and 0.702 (0.678, 0.726), respectively, whereas the confidence interval overlaps with that of Cross-TCR Interpreter, which attains 0.827 (0.806, 0.846), and these two methods are therefore not distinguished. The same is the scenario with respect to average precision, where the proposed approach attains 0.662 (0.628, 0.694) against 0.589 (0.552, 0.625), 0.645 (0.618, 0.684), 0.464 (0.426, 0.502) and 0.453 (0.414, 0.492). In case of TPP-III the proposed approach attains the highest AUC of 0.693 (0.579, 0.801) against 0.642 (0.533, 0.752), 0.550 (0.393, 0.709), 0.584 (0.430, 0.722) and 0.488 (0.353, 0.629). Only 18 binding pairs are present in this test set and the confidence intervals overlap, and the result is therefore reported as consistent in direction with those obtained on the other two data-sets.

**Table 6.** Performance on the McPAS-TCR data-set. For every index the estimate is reported along-with the 95% confidence interval. The best result per row is **boldfaced** only in those cases where its confidence interval does not overlap with that of any of the other models. The accuracy, the sensitivity, the specificity and the F1-score are computed at a fixed decision threshold of 0.50, and are therefore affected by the calibration of a method, as discussed in Section 3.7; a specificity of 1.0000 along-with a sensitivity of 0.0000 indicates that no pair of the test set is predicted as binding. CTI = Cross-TCR Interpreter, AE = autoencoder, LSTM = long short-term memory.

| Task | Index | MIXaTCR | NetTCR-2.0 | CTI | ERGO-II (AE) | ERGO-II (LSTM) |
|---|---|---|---|---|---|---|
| TPP-I | AUC-ROC | 0.6702 [0.5409, 0.7890] | 0.9242 [0.8630, 0.9724] | 0.8836 [0.7572, 0.9818] | 0.4203 [0.2917, 0.5506] | 0.5032 [0.3518, 0.6515] |
|  | Avg. Precision | 0.3737 [0.2415, 0.5514] | 0.7598 [0.6020, 0.9063] | 0.8083 [0.6617, 0.9370] | 0.1794 [0.1150, 0.2921] | 0.2547 [0.1482, 0.4492] |
|  | Accuracy | 0.7647 [0.7059, 0.8235] | 0.8333 [0.7843, 0.8824] | 0.8922 [0.8333, 0.9510] | 0.3725 [0.2843, 0.4706] | 0.7941 [0.7157, 0.8725] |
|  | Sensitivity | 0.1905 [0.0476, 0.3810] | 0.3333 [0.1429, 0.5238] | 0.8095 [0.6190, 0.9524] | 0.5714 [0.3636, 0.7858] | 0.0476 [0.0000, 0.1600] |
|  | Specificity | 0.9136 [0.8519, 0.9753] | 0.9630 [0.9136, 1.0000] | 0.9136 [0.8519, 0.9753] | 0.3210 [0.2250, 0.4231] | 0.9877 [0.9600, 1.0000] |
|  | F1-Score | 0.2500 [0.0667, 0.4444] | 0.4516 [0.2222, 0.6471] | 0.7556 [0.6222, 0.8837] | 0.2727 [0.1500, 0.3913] | 0.0870 [0.0667, 0.2857] |
| TPP-II | AUC-ROC | 0.8392 [0.8197, 0.8573] | 0.7791 [0.7559, 0.8027] | 0.8270 [0.8063, 0.8463] | 0.7179 [0.6961, 0.7404] | 0.7021 [0.6782, 0.7256] |
|  | Avg. Precision | 0.6621 [0.6279, 0.6943] | 0.5891 [0.5519, 0.6250] | 0.6447 [0.6175, 0.6842] | 0.4637 [0.4260, 0.5022] | 0.4531 [0.4136, 0.4921] |
|  | Accuracy | 0.8542 [0.8428, 0.8647] | 0.8709 [0.8616, 0.8800] | 0.8582 [0.8471, 0.8690] | 0.5571 [0.5412, 0.5731] | 0.8167 [0.8030, 0.8294] |
|  | Sensitivity | 0.5909 [0.5505, 0.6313] | 0.4428 [0.4024, 0.4832] | 0.5438 [0.5017, 0.5842] | **0.7441 [0.7108, 0.7786]** | 0.3754 [0.3362, 0.4148] |
|  | Specificity | 0.9077 [0.8964, 0.9183] | **0.9579 [0.9501, 0.9648]** | 0.9220 [0.9121, 0.9319] | 0.5192 [0.5017, 0.5363] | 0.9063 [0.8961, 0.9170] |
|  | F1-Score | 0.5778 [0.5462, 0.6081] | 0.5367 [0.4984, 0.5754] | 0.5642 [0.5298, 0.5965] | 0.3620 [0.3377, 0.3862] | 0.4088 [0.3720, 0.4446] |
| TPP-III | AUC-ROC | 0.6928 [0.5791, 0.8006] | 0.6420 [0.5331, 0.7517] | 0.5504 [0.3929, 0.7094] | 0.5835 [0.4298, 0.7224] | 0.4879 [0.3527, 0.6291] |
|  | Avg. Precision | 0.1882 [0.1306, 0.3143] | 0.1984 [0.1134, 0.3449] | 0.2250 [0.1052, 0.4122] | 0.1461 [0.0806, 0.2793] | 0.1629 [0.0691, 0.3581] |
|  | Accuracy | 0.8639 [0.8284, 0.8935] | 0.8343 [0.7929, 0.8698] | 0.8698 [0.8343, 0.8994] | 0.4379 [0.3669, 0.5089] | 0.8935 [0.8462, 0.9408] |
|  | Sensitivity | 0.1111 [0.0000, 0.2778] | 0.0556 [0.0000, 0.1667] | 0.1111 [0.0000, 0.2778] | **0.7222 [0.5000, 0.9167]** | 0.0000 [0.0000, 0.0000] |
|  | Specificity | 0.9536 [0.9139, 0.9868] | 0.9272 [0.8808, 0.9669] | 0.9603 [0.9272, 0.9868] | 0.4040 [0.3289, 0.4832] | **1.0000 [1.0000, 1.0000]** |
|  | F1-Score | 0.1481 [0.0667, 0.3448] | 0.0667 [0.0556, 0.2222] | 0.1538 [0.0690, 0.3704] | 0.2149 [0.1167, 0.3121] | - |

It is to be noted that in TPP-II of this data-set ERGO-II (AE) attains the highest sensitivity among the five models, that is, 0.744 (0.711, 0.779), along-with the lowest specificity, that is, 0.519 (0.502, 0.536), and the lowest accuracy. This is a consequence of the calibration of this method rather than of the quality of its ranking, as discussed in Section 3.7, since at the threshold of 0.50 it declares a little more than one half of the test set as binding. A comparable effect is observed in TPP-I and TPP-III of this data-set, where the same variant attains the lowest specificity and the lowest accuracy among the five models. The ordering with respect to AUC-ROC and average precision, which do not depend on the threshold, is unaffected by this property, and the comparison is therefore drawn with respect to these two indices.

On the other hand, in case of TPP-I of this data-set NetTCR-2.0 outperformed the proposed approach with respect to both the threshold-independent indices, attaining an AUC of 0.924 (0.863, 0.972) against 0.670 (0.541, 0.789), and Cross-TCR Interpreter attains 0.884 (0.757, 0.982). It is to be noted that this is also the most epitope-saturated task of the present study, as the epitope-identity control itself attains an AUC of 0.865 in this case. The proposed architecture does not construct any representation of the epitope that is independent of the receptor, as the epitope enters the model only as the attended sequence of the chain-wise cross-attention. Therefore, the regularity that is present between the epitope and the label in this task cannot be utilized by the proposed approach. The same property of the architecture accounts for the improvement that is attained by it in those tasks where such a regularity is absent. This explanation is supported by the behaviour of ERGO-II on the same task, as the two variants of this method, which likewise embed the epitope jointly with the receptor and which are run here without the gene segments and the MHC allele, attain an AUC of 0.420 (0.292, 0.551) and 0.503 (0.352, 0.652), that is, at or below chance. The difficulty of this task is therefore shared by the architectures that model the interaction rather than the identity of the epitope, and is not peculiar to the proposed approach.

Considering the three data-sets together, out of the nine cases under study the lower confidence bound of the proposed approach exceeds the epitope-identity control in seven cases. Further, the proposed approach attains the highest AUC in TPP-III of all the three data-sets, which is the only task in which the control is at chance.

### 4.7. Results on Per-Peptide Prediction

For a more detailed evaluation of the performance, the average precision is computed separately for the most frequent epitopes of the TPP-II test set of the CROSSTCR and the McPAS-TCR data-sets, as illustrated in Figure 3 and Figure 4, respectively. In these figures, the number of interactions of an epitope along-with the proportion of the binding pairs of that epitope are also depicted, along-with the average precision attained by the proposed approach, NetTCR-2.0 and Cross-TCR Interpreter. The corresponding analysis is not carried out for the VDJdb data-set, as all the binding pairs of its TPP-II task are associated with a single epitope, as discussed in Section 4.3, and a comparison across the epitopes is therefore not meaningful in case of this data-set.

**Figure 3:**
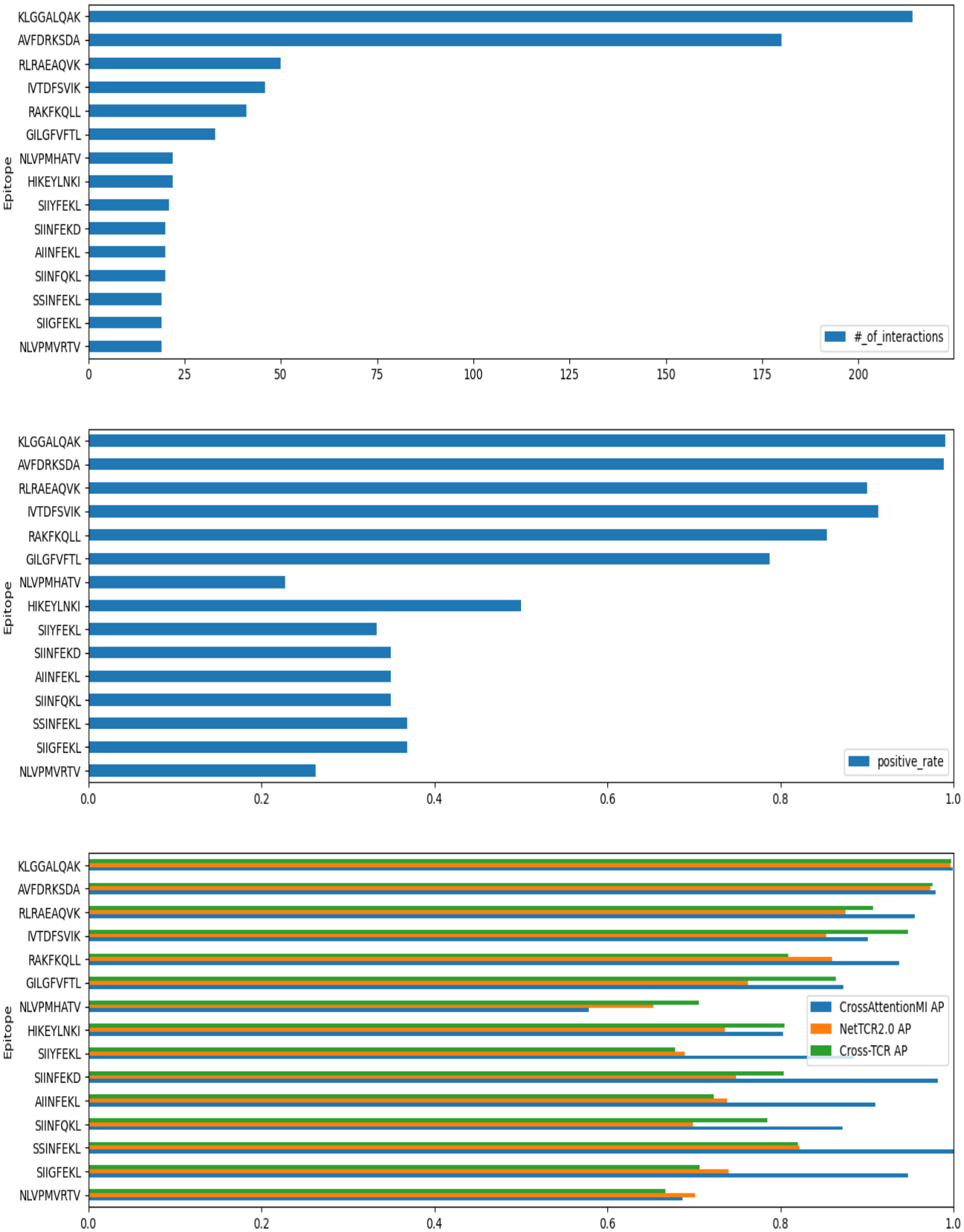
Number of interactions, proportion of binding pairs, and average precision of MIXaTCR, NetTCR-2.0 and Cross-TCR Interpreter for the most frequent peptides of the TPP-II test set of the CROSSTCR data-set.

**Figure 4:**
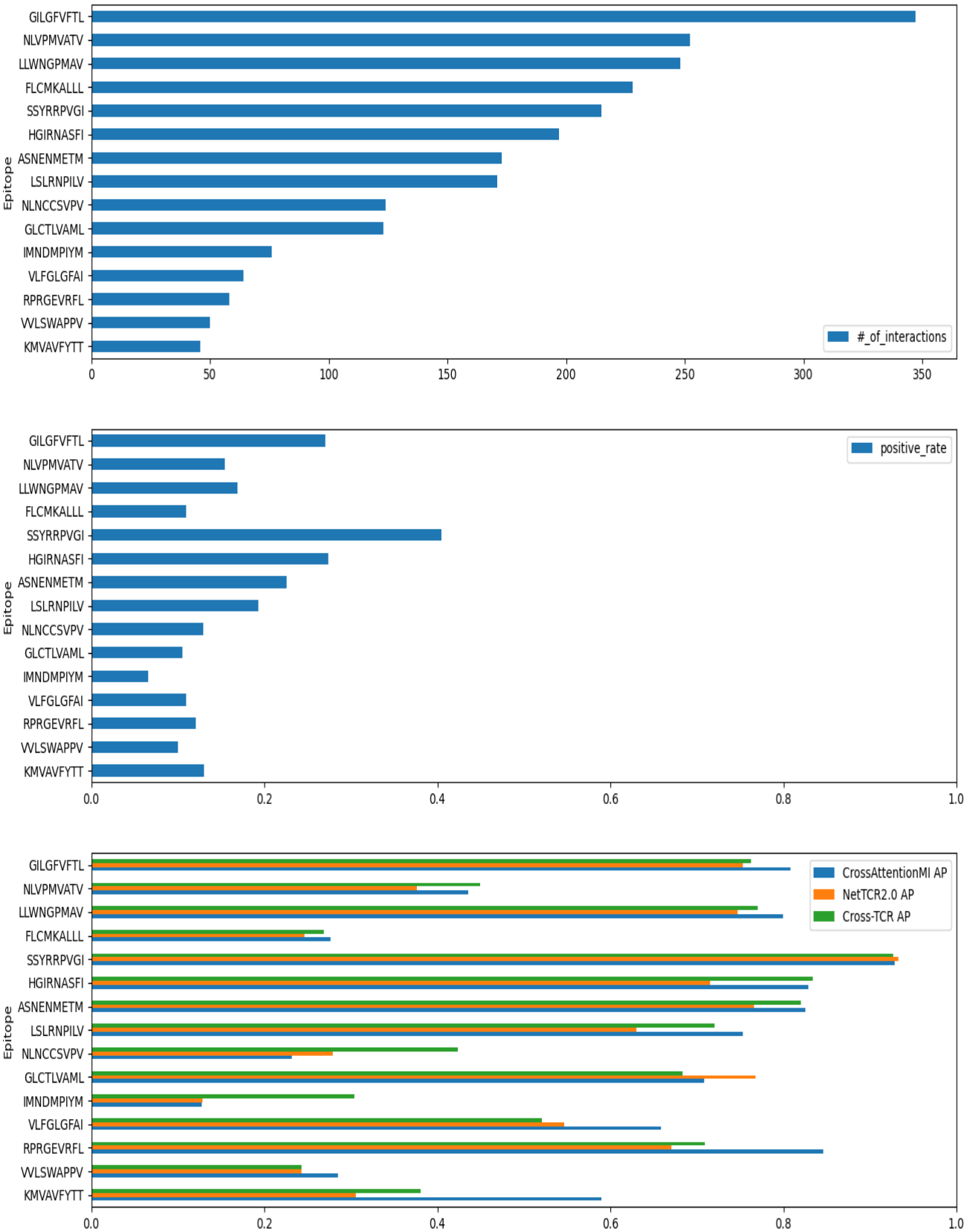
Number of interactions, proportion of binding pairs, and average precision of MIXaTCR, NetTCR-2.0 and Cross-TCR Interpreter for the most frequent epitopes of the TPP-II test set of the McPAS-TCR data-set.

From Figure 3 it is seen that in case of the CROSSTCR data-set the proposed approach attains the highest average precision for seven of the ten most frequent peptides, whereas Cross-TCR Interpreter and NetTCR-2.0 attain a higher value for two peptides and one peptide, respectively. It is also seen that in case of the peptides having a lower proportion of binding pairs, the proposed approach attains a higher average precision as compared to the other two methods. This indicates that the proposed approach is effectively handling the specificity along-with the sensitivity, and that the improvement is not restricted to the peptides that are abundantly represented in the training set.

A comparable behaviour is obtained in case of the McPAS-TCR data-set. From Figure 4 it is seen that among the fifteen most frequent epitopes of its TPP-II test set the proposed approach attains the highest average precision for ten of them, whereas Cross-TCR Interpreter and NetTCR-2.0 attain a higher value for four epitopes and one epitope, respectively. The largest margins in favour of the proposed approach are obtained for the epitopes KMVAVFYTT and RPRGEVRFL, for which it attains 0.59 and 0.84 as against 0.38 and 0.70 attained by the better of the two existing methods. Whereas, the epitopes for which Cross-TCR Interpreter attains an appreciably higher value, namely NLNCCSVPV and IMNDMPIYM, are among those having the lowest proportion of binding pairs in this test set. It is also seen that the epitope SSYRRPVGI, which has the highest proportion of binding pairs among the fifteen, is predicted well by all the three methods, whereas the ordering of the methods on the remaining epitopes does not follow the number of interactions. It is to be noted that for several of the epitopes the three values lie within a few hundredths of one another, on account of which the per-epitope decomposition is to be read as an indication of the consistency of the improvement across the epitopes rather than as a set of individual comparisons.

### 4.8. Statistical Comparison of the ROC Curves

The differences between the areas under the curve that are reported in Tables 4, 5 and 6 have been tested for significance through DeLong’s test, which is described in Section 3.8.5. The test has been applied to the TPP-II and TPP-III tasks, that is, to those tasks on which the models are to be distinguished. Four of the nine test sets are excluded, namely the TPP-I task of all the three data-sets along-with the TPP-II task of the VDJdb data-set, for the reasons that are stated below.

In case of the CROSSTCR and the McPAS-TCR data-sets, the epitope-identity control of TPP-I attains an area of 0.843 and 0.865, respectively, as reported in Table 3. The greater part of the attainable performance on this task is therefore available without the receptor, and a comparison drawn on it would reflect the extent to which a model exploits the identity of the epitope rather than the extent to which it models the interaction. In case of the CROSSTCR data-set the task is in addition saturated, as all the five models attain an area above 0.998 and the differences among them appear in the third decimal place only. In case of the VDJdb data-set the control of TPP-I is 0.521, that is, close to chance, so that the foregoing argument does not apply; this task is excluded because it contains 19 pairs of which 5 are binding, which is too small a number for the test to resolve a difference of any magnitude.

The TPP-II task of the VDJdb data-set is excluded on a different ground. All the binding pairs of this task are associated with a single epitope and every model attains an area of 1.000 on it, as discussed in Section 4.3. Consequently every binding pair is ranked above every non-binding pair by every model, on account of which the difference between any two areas is exactly zero and the variance of that difference, which is estimated from the structural components of Equation 12, is also exactly zero. The statistic of Equation 13 is therefore undefined on this task, rather than merely non-significant.

Five test sets accordingly remain, namely TPP-II and TPP-III of the CROSSTCR and the McPAS-TCR data-sets along-with TPP-III of the VDJdb data-set. Four comparisons are drawn within each of them, that is, one against each of the four existing models, and the *p*-values are corrected by the Holm procedure within every test set over these four comparisons. The results of the test are reported in Table 7, and the corresponding ROC curves are depicted in Figure 5 and Figure 6.

**Table 7.**
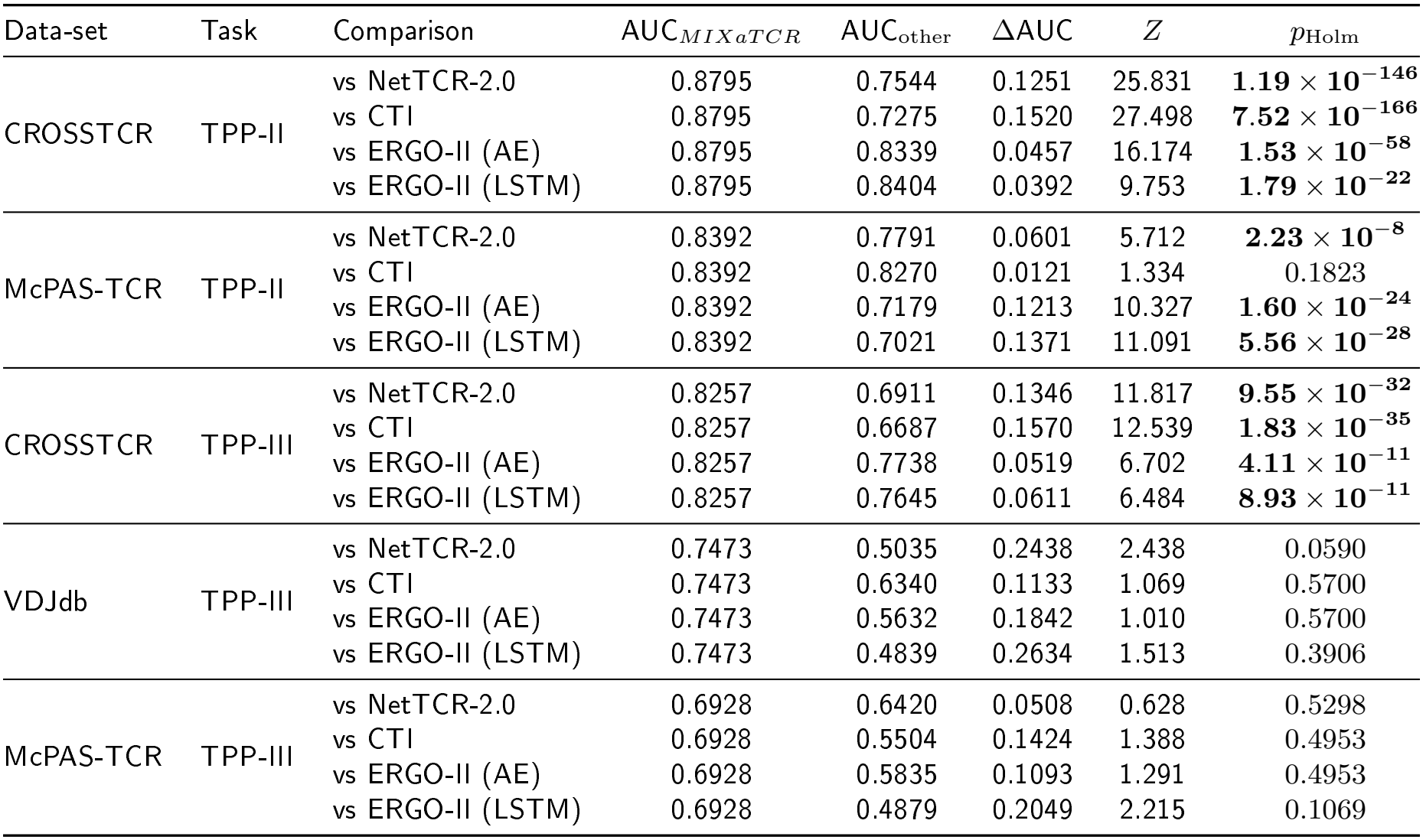
Comparison of the areas under the curve through DeLong’s test. ΔAUC is the difference between the area attained by MIXaTCR and that attained by the other model. Within every test set the *p*-values are corrected by the Holm procedure over the four comparisons of that test set, and the significant values are **boldfaced.** CTI = Cross-TCR Interpreter, AE = autoencoder, LSTM = long short-term memory.

| Data-set | Task | Comparison | AUC<sub>*MIXaTCR*</sub> | AUC<sub>other</sub> | ΔAUC | *Z* | *p*<sub>Holm</sub> |
|---|---|---|---|---|---|---|---|
| CROSSTCR | TPP-II | vs NetTCR-2.0 | 0.8795 | 0.7544 | 0.1251 | 25.831 | **1.19 × 10<sup>−146</sup>** |
|  |  | vs CTI | 0.8795 | 0.7275 | 0.1520 | 27.498 | **7.52 × 10<sup>−166</sup>** |
|  |  | vs ERGO-II (AE) | 0.8795 | 0.8339 | 0.0457 | 16.174 | **1.53 × 10<sup>−58</sup>** |
|  |  | vs ERGO-II (LSTM) | 0.8795 | 0.8404 | 0.0392 | 9.753 | **1.79 × 10<sup>−22</sup>** |
| McPAS-TCR | TPP-II | vs NetTCR-2.0 | 0.8392 | 0.7791 | 0.0601 | 5.712 | **2.23 × 10<sup>−8</sup>** |
|  |  | vs CTI | 0.8392 | 0.8270 | 0.0121 | 1.334 | 0.1823 |
|  |  | vs ERGO-II (AE) | 0.8392 | 0.7179 | 0.1213 | 10.327 | **1.60 × 10<sup>−24</sup>** |
|  |  | vs ERGO-II (LSTM) | 0.8392 | 0.7021 | 0.1371 | 11.091 | **5.56 × 10<sup>−28</sup>** |
| CROSSTCR | TPP-III | vs NetTCR-2.0 | 0.8257 | 0.6911 | 0.1346 | 11.817 | **9.55 × 10<sup>−32</sup>** |
|  |  | vs CTI | 0.8257 | 0.6687 | 0.1570 | 12.539 | **1.83 × 10<sup>−35</sup>** |
|  |  | vs ERGO-II (AE) | 0.8257 | 0.7738 | 0.0519 | 6.702 | **4.11 × 10<sup>−11</sup>** |
|  |  | vs ERGO-II (LSTM) | 0.8257 | 0.7645 | 0.0611 | 6.484 | **8.93 × 10<sup>−11</sup>** |
| VDJdb | TPP-III | vs NetTCR-2.0 | 0.7473 | 0.5035 | 0.2438 | 2.438 | 0.0590 |
|  |  | vs CTI | 0.7473 | 0.6340 | 0.1133 | 1.069 | 0.5700 |
|  |  | vs ERGO-II (AE) | 0.7473 | 0.5632 | 0.1842 | 1.010 | 0.5700 |
|  |  | vs ERGO-II (LSTM) | 0.7473 | 0.4839 | 0.2634 | 1.513 | 0.3906 |
| McPAS-TCR | TPP-III | vs NetTCR-2.0 | 0.6928 | 0.6420 | 0.0508 | 0.628 | 0.5298 |
|  |  | vs CTI | 0.6928 | 0.5504 | 0.1424 | 1.388 | 0.4953 |
|  |  | vs ERGO-II (AE) | 0.6928 | 0.5835 | 0.1093 | 1.291 | 0.4953 |
|  |  | vs ERGO-II (LSTM) | 0.6928 | 0.4879 | 0.2049 | 2.215 | 0.1069 |

**Figure 5:**
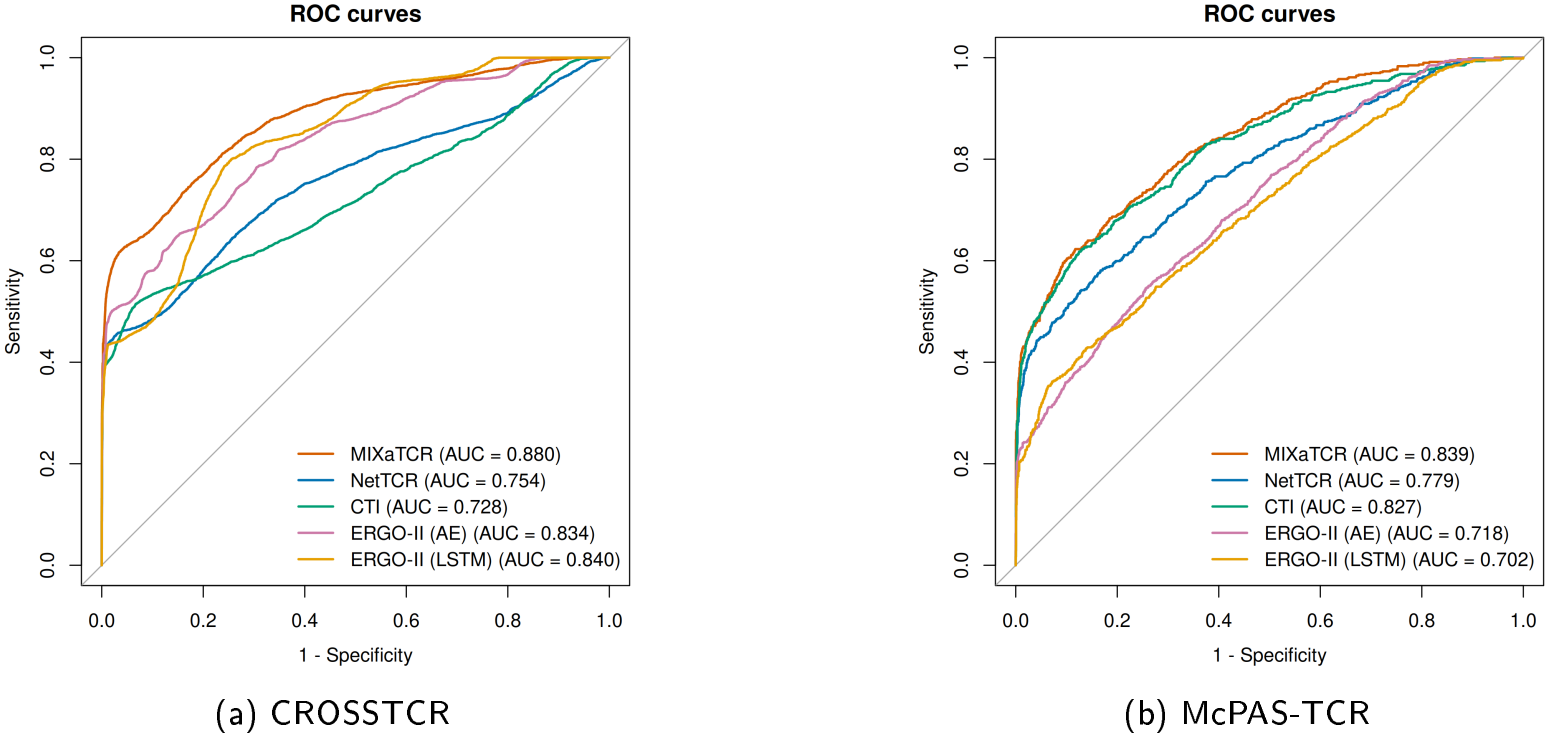
ROC curves of the models under comparison on the TPP-II task of the CROSSTCR and the McPAS-TCR data-sets.

**Figure 6:**
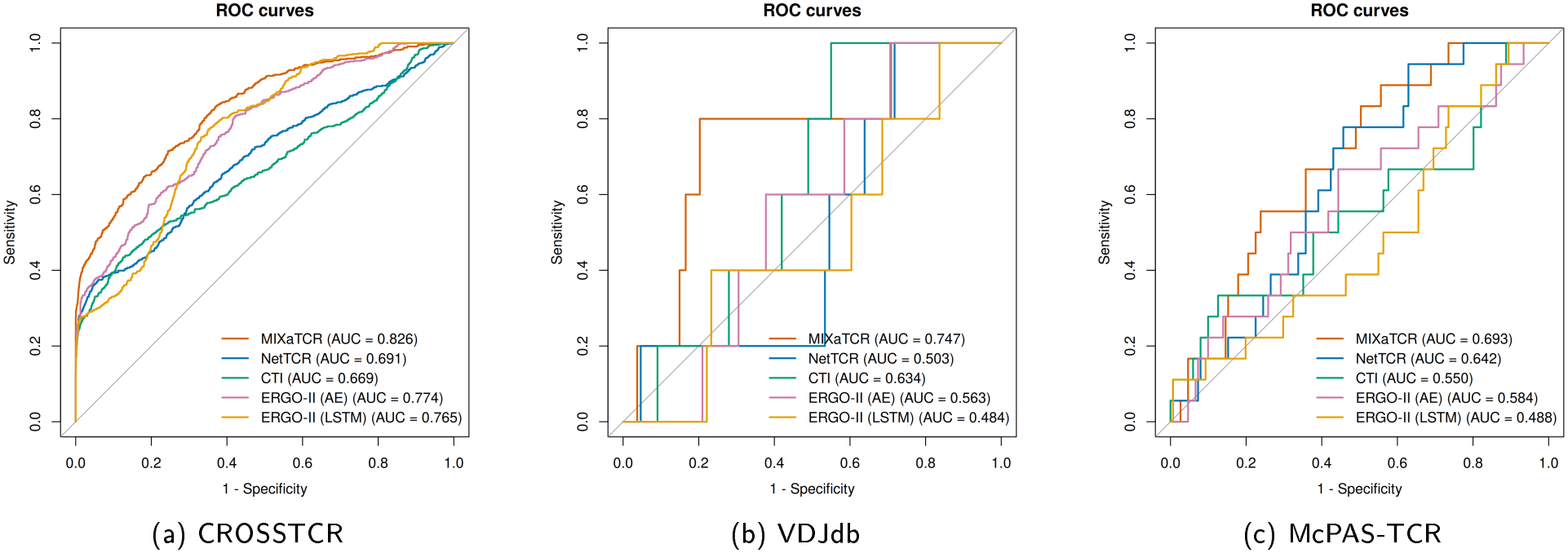
ROC curves of the models under comparison on the TPP-III task of the three data-sets.

From Table 7 it is seen that in case of the CROSSTCR data-set the proposed approach attains a significantly higher area than every existing model, in TPP-II as well as in TPP-III. In TPP-II the difference against NetTCR-2.0 is 0.1251 with *Z* = 25.831 and a corrected *p*-value of 1.19 *×*10^*−*146^, and the difference against Cross-TCR Interpreter is 0.1520 with *Z* = 27.498 and a corrected *p*-value of 7.52*×*10^*−*166^. The two variants of ERGO-II are the closest competitors in this task, the differences against them being 0.0457 and 0.0392 only; however, both of these differences remain significant, with *Z* = 16.174 and *Z* = 9.753 and corrected *p*-values of 1.53 *×*10^*−*58^ and 1.79 *×*10^*−*22^, respectively. In TPP-III the four differences are 0.1346, 0.1570, 0.0519 and 0.0611, and all of them are significant, the largest corrected *p*-value among them being 8.93 *×*10^*−*11^. These are the most significant differences of the present study, which is consistent with the number of pairs that are present in the two test sets of this data-set.

In case of TPP-II of the McPAS-TCR data-set the proposed approach attains a significantly higher area than NetTCR-2.0 along-with both the variants of ERGO-II, the differences being 0.0601, 0.1213 and 0.1371, along-with corrected *p*-values of 2.23 *×*10^*−*8^,1.60 *×*10^*−*24^ and 5.56*×* 10^*−*28^, respectively. Whereas, the difference against Cross-TCR Interpreter in the same task is 0.0121 only, with a corrected *p*-value of 0.1823, and the two methods are therefore not distinguished. In TPP-III of this data-set none of the four differences is significant, the smallest corrected *p*-value being 0.1069, as only 18 binding pairs are present in this test set.

In case of TPP-III of the VDJdb data-set none of the four differences is found to be significant either. The largest difference of this task is 0.2634, which is obtained against ERGO-II (LSTM), and the smallest corrected *p*-value is 0.0590, which is obtained against NetTCR-2.0. It is to be noted that this test set contains 5 binding pairs only, and that the correction is applied over the four comparisons of the task; the difference against NetTCR-2.0 would attain significance if it were tested in isolation, as the uncorrected *p*-value is 0.0148. This result is therefore reported as consistent in direction with those obtained on the other two data-sets, but not as significant.

In all the twenty comparisons the conclusion that is drawn from DeLong’s test agrees with the one that is drawn from the confidence intervals of Tables 4, 5 and 6, that is, every difference that is found to be significant is one in which the two confidence intervals are disjoint, and every difference that is not found to be significant is one in which they overlap. Such an agreement is not to be expected in general, as the confidence intervals are computed separately for each model and therefore ignore the fact that the models are scored on identical pairs, whereas DeLong’s test takes the resulting correlation into account and is consequently the more powerful of the two criteria. In the present study the two criteria coincide because the differences are either large in relation to the width of the intervals, as in case of the CROSSTCR data-set, or the test sets are too small for either of the two criteria to resolve them. Considering the twenty comparisons together, the proposed approach attains a significantly higher area in eleven of them, is not distinguished from the existing model in nine, and is not found to be significantly lower in any of them. All the eleven significant differences are obtained on the two test sets of the CROSSTCR data-set and on TPP-II of the McPAS-TCR data-set, that is, on the three test sets which contain more than five hundred binding pairs each. In particular, all the four comparisons of TPP-III of the CROSSTCR data-set are significant, which is the only well-populated task in which the epitope-identity control is at chance.

### 4.9 MD Trajectory Stability Supports Downstream Contact Analysis

Prior to the analysis of the contact frequency, the global stability of the trajectory has been confirmed for the 3PWP system (Figure 7). The backbone RMSD, of which the plotted mean is 0.249 nm and the plotted maximum is 0.400 nm after the exclusion of 256 periodic-boundary imaging artefacts for the purpose of visualization, along-with the radius of gyration, of which the mean is 3.861 ± 0.020 nm, indicate that the complex remained compact and structurally stable throughout the 50 ns trajectory. The component-resolved Cα-RMSF, of which the global mean is 0.147 nm, shows a localized flexibility in the peripheral regions of the MHC along-with the CDR loops. Whereas, the peptide and the residues of the core interface exhibit a restricted mobility, which is consistent with a stable recognition complex. These characteristics support the use of the 3PWP trajectory as a dynamic structural reference for the validation of the attention weights.

**Figure 7:**
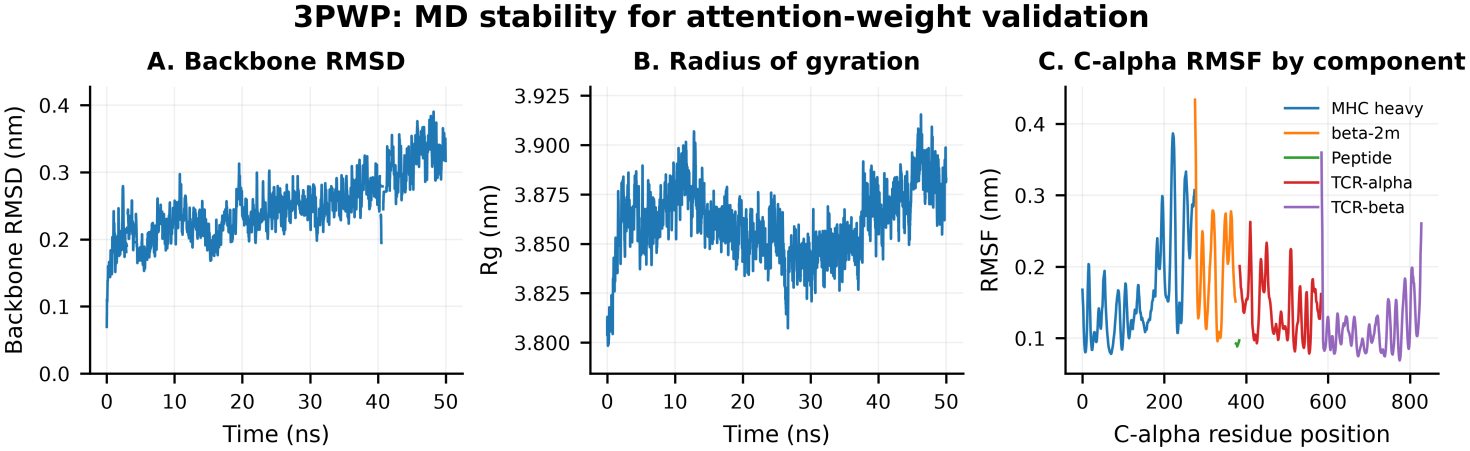
MD stability of the 3PWP benchmark TCR-pMHC complex used for attention-weight validation. Panels show (left) backbone RMSD, (center) radius of gyration, and (right) component-resolved C*α*-RMSF over the 50 ns production trajectory. RMSF components: MHC heavy chain, *β*_2_-microglobulin, peptide, TCR*α*, TCR*β*. Isolated RMSD spike artefacts caused by periodic-boundary imaging were removed for visualization only; raw values are retained in the accompanying summary CSV. The stable RMSD (mean 0.249 nm) and *R*_*g*_ (mean 3.861 nm) confirm that the complex remained compact and structurally interpretable throughout the trajectory.

### 4.10. Crystallographic Ground Truth: The 3PWP TCR-Peptide Interface

The experimentally resolved 3PWP TCR-pMHC crystal structure establishes the reference binding geometry against which both attention weights and MD contacts are evaluated (Figure 8). The peptide LGYGFVNYI occupies the HLA-A02:01 binding groove with its central residues G4 and F5 engaged by the TCRα CDR3 loop via THR98, ASP99, and SER100. The binding-pocket surface at this region displays hydrogen-bond donor properties at ASP99 and acceptor properties at SER100 and THR98, consistent with polar contacts to the peptide backbone and side chains. On the TCRβ side, LEU98 and PRO103 engage the C-terminal half of the peptide (V6-Y8), with the local surface exhibiting predominantly acceptor character. This crystallographic interface defines the peptide-contact core, G4/F5 for TCRα, F5/V6/N7/Y8 for TCRβ, that serves as the reference for evaluating attention and MD predictions.

**Figure 8:**
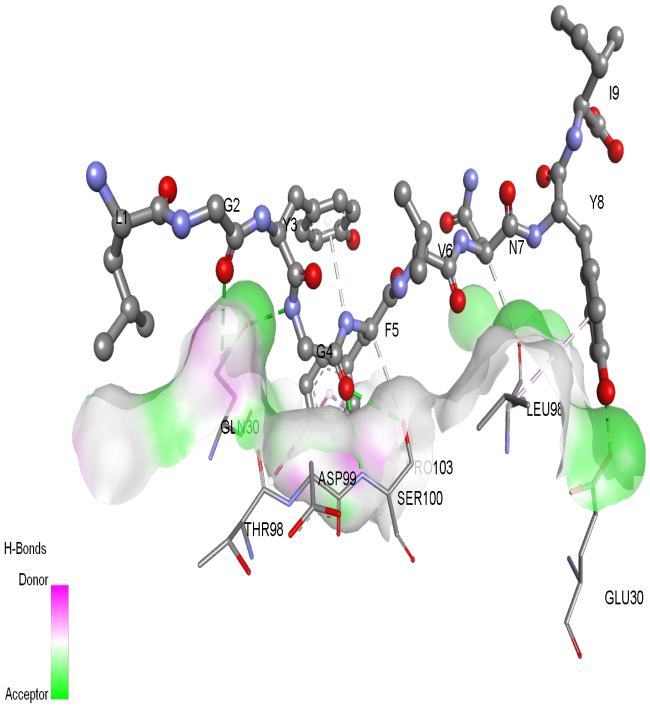
Crystallographic ground truth of the 3PWP TCR-peptide interface. The peptide LGYGFVNYI is shown as a ball-and-stick model (one-letter residue labels L1-I9). Interacting TCR residues (THR98, ASP99, SER100, PRO103 from TCR*α*; LEU98 from TCR*β*) are shown as sticks (three-letter labels). The semi-transparent binding-pocket surface is colored by H-bond donor (magenta) and acceptor (green) properties. Dashed lines indicate polar contacts. This interface was used as the reference for comparing MIXaTCR attention weights and MD-derived contact stability. Figure is prepared using the Biovia Discovery Studio Client v26.1.0.25288.

### 4.11. Attention Maps Identify the Crystallographic Contact Core in 3PWP

In order to assess the interpretability of the proposed approach, the attention maps have been generated from the cross-attention module, the distributions of the attention scores have been analyzed, and the same are visualized as heatmaps. The model has been trained on the combined data of the CROSSTCR, the McPAS-TCR and the VDJdb data-sets, and its performance has then been evaluated on 109 known TCR-peptide binding structures of the PDB. A structure is assigned as a true binder if the predicted binding probability exceeds 0.5, and as a non-binder otherwise, and out of the 109 structures 62 met this threshold. The average attention weight maps have then been generated for the five structures having the highest binding probability. The result of the 3PWP structure is presented here as a representative example, whereas the results of the remaining structures are reported in the supplementary file.

For every sample, the cross-attention weight matrices have been extracted from the ensemble-averaged predictions of the model, which generates three complementary attention matrices: (1) *TCRα-Peptide Attention*, capturing how individual α-chain residues attend to peptide positions; (2) *TCRβ-Peptide Attention*, encoding β-chain to peptide interactions; and (3) *TCRα-TCRβ Attention*, revealing intra-TCR domain coordination. Each attention matrix encodes the normalized weights across the 8 heads of the multi-head attention layer. The x-axis denotes the positions of the amino acids of the ligand sequence, that is, of the peptide or of a chain of the receptor, whereas the y-axis represents the positions of the cognate partner sequence. The colour gradient, which progresses from dark blue in case of a minimal attention through cyan and yellow to red-orange in case of a maximal attention, indicates the magnitude of the attention weight that is assigned by the model. In order to identify the residue pairs of a high biological relevance, an empirical thresholding strategy has been applied, in which a residue pair is classified as a strong interaction if its attention weight exceeds the mean along-with 1.5 times the standard deviation of the flattened attention matrix. This approach accounts for the distribution of the attention weights within each sample, as the model may exhibit different scales of attention across distinct complexes. strong interactions for 3PWP are highlighted in Figure 9 with white rounded boxes and annotated with their normalized attention values.

**Figure 9:**
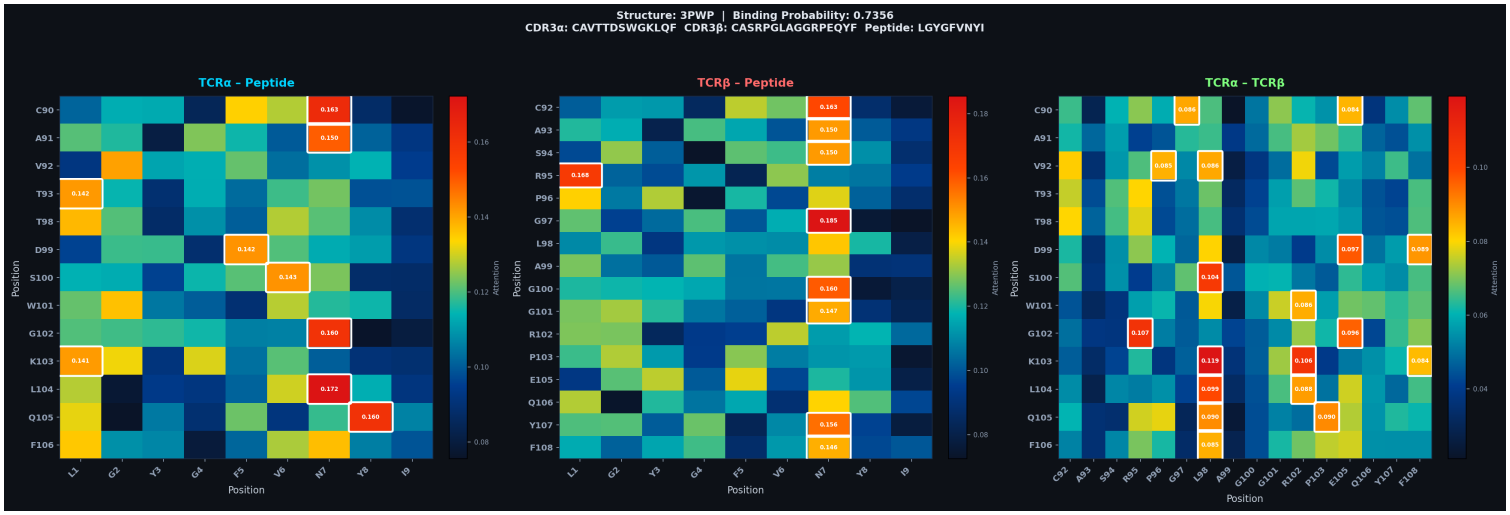
MIXaTCR attention-weight heatmaps for 3PWP. TCR*α*-peptide (left), TCR*β*-peptide (center), TCR*α*-TCR*β* (right). CDR3*α*: CAVTTDSWGKLQF; CDR3*β*: CASRPGLAGGRPEQYF; peptide: LGYGFVNYI; binding probability: 0.7356. Annotated cells show the highest-weight residue pairs. Top attention pairs in TCR*α* pathway: D99-G4 (0.142), S100-V6 (0.143), L104-F5 (0.172). Top TCR*β* pairs: G97/G100-N7 (0.165/0.160).

For 3PWP (CDR3α: CAVTTDSWGKLQF; CDR3β: CASRPGLAGGRPEQYF; peptide: LGYGFVNYI; binding probability 0.7356), these thresholded attention maps are shown in Figure 9. In the TCRα-peptide pathway, the highest-ranked attention pairs include D99-G4 (0.142), S100-V6 (0.143), L104-F5 (0.172), Q105-Y8 (0.160), and G102-N7 (0.160). Critically, residues D99 and S100, the two TCRα residues with direct polar contacts in the crystal structure, both appear among the top-ranked attention positions, and their attention-highlighted peptide targets (G4 and F5/V6) correspond precisely to the crystallographic contact core. This concordance across an independent data modality (sequence-derived attention vs. structural contacts) provides direct support for the biological relevance of the MRMS-weighted attention mechanism.

In the TCRβ-peptide pathway, the highest-ranked attention pairs include G97-N7 (0.165), G100-N7 (0.160), G100-Y8 (0.147), G101-N7, and Y107/F108-N7/Y8 (0.156/0.148). The model positions the dominant TCRβ recognition signal on peptide positions N7 and Y8, the same C-terminal peptide region engaged by LEU98 and PRO103 in the crystal structure. The TCRα-TCRβ cross-attention map identifies co-recognition pairs involving D99/S100 on TCRα against L98/G100/G101 on TCRβ, reflecting intra-receptor coordination of the peptide-binding interface.

### 4.12. MD Contact Analysis Confirms Dynamic Stability of the Attention-Highlighted Interface in 3PWP

CDR3-focused MD contact-frequency analysis for 3PWP (CDR3 MD persistence score: 0.720) is shown in Figure 10. In the TCR*α*-peptide contact map, the dominant high-frequency contacts are T98-G4, T98-F5, D99-G4, D99-F5, S100-G4, S100-F5, and S100-V6 (contact frequency ≥ 0.6). This MD-supported contact core replicates the crystallographic interface (THR98/ASP99/SER100 engaging G4-F5) and directly confirms the attention-highlighted pairs D99-G4 and S100-V6. In the TCR*β*-peptide contact map, the most persistent contacts are L98-V6, L98-N7, L98-Y8, G100-N7, G101-F5, and P103-F5. Temporal-persistence analysis shows that TCR*β* contacts L98-Y8, L98-V6, L98-N7, G100-N7, and P103-F5 are maintained across the majority of the 50 ns trajectory, while TCR*α* contacts S100-G4 and D99-F5 are present but show greater intermittency, consistent with CDR3*α*’s anchoring role relative to the dominant CDR3*β* specificity-determining function.

**Figure 10:**
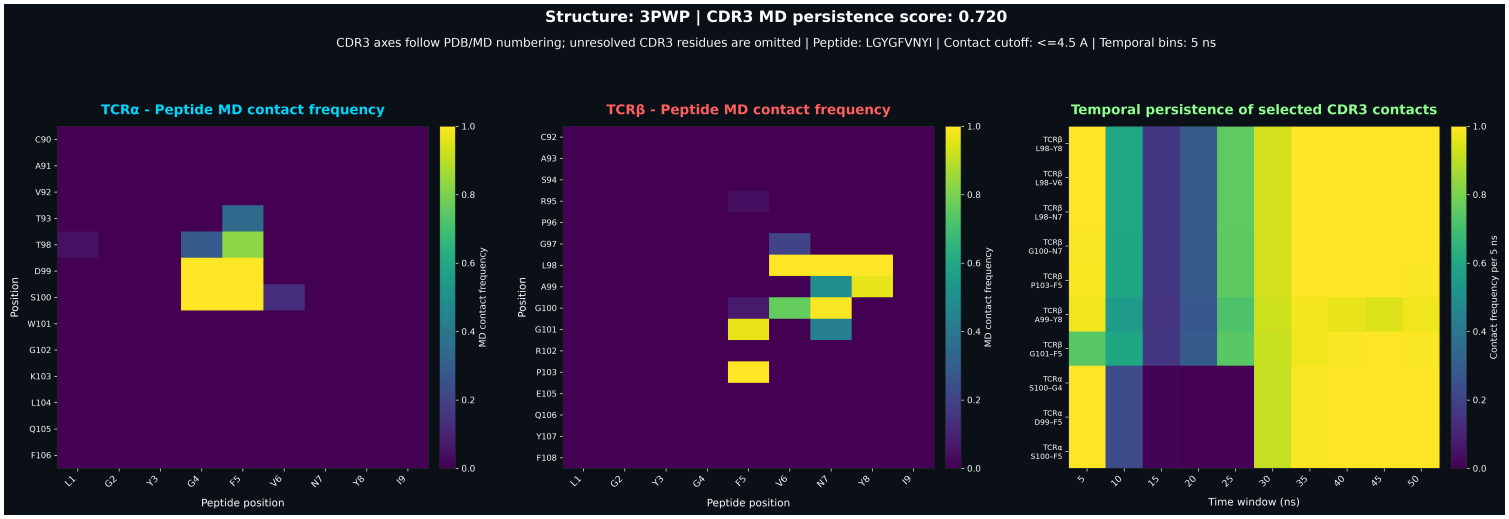
CDR3-focused MD contact-frequency and temporal-persistence maps for 3PWP. CDR3 axes follow PDB/MD numbering; unresolved CDR3 residues omitted. Contact cutoff: ≤ 4.5 Å heavy-atom distance. Temporal bins: 5 ns. CDR3 MD persistence score: 0.720. Left: TCR*α*-peptide contact map (dominant contacts: T98/D99/S100 engaging G4-F5/V6). Center: TCR*β*-peptide contact map (dominant contacts: L98-V6/N7/Y8, G100-N7, G101-F5, P103-F5). Right: Temporal persistence of top CDR3 contacts; TCR*β* contacts L98-Y8, L98-V6 and L98-N7 are sustained across most time windows.

### 4.13. CDR3-Restricted Attention-MD Overlap Quantification

The precision along-with the recall, restricted to the CDR3 region, have been computed for both the TCR*α* and the TCR*β* pathways of the 3PWP system, and are reported in Table 8. Under the permissive definition of a contact, that is, contact_frequency > 0, the precision and the recall of the exact residue pair are 0.222 and 0.200 in case of TCR*α* and 0.333 and 0.176 in case of TCR*β*. The overlap at the level of the peptide position is substantially stronger in case of TCR*α*, the precision and the recall being 0.600 and 0.750, which confirms that the attention weights correctly localize the G4-F5 contact core of the peptide even where all the individual assignments of the residues of the receptor do not match the trajectory. In case of TCR*β* the recall at the level of the peptide position is lower, that is, 0.167, which reflects the conservative localization of the signal of the *β* chain to the central positions of the peptide, that is, F5-V6, whereas the contacts of the simulation extend further towards Y8 through the persistent interactions of L98.

**Table 8.** CDR3-Restricted Attention-MD Overlap.

| **System** | **Chain** | **Overlap level** | *N*<sub>att</sub> | *N*<sub>MD</sub> | *N*<sub>overlap</sub> | **Precision** | **Recall** |
|---|---|---|---|---|---|---|---|
| 3PWP | TCR*α* | Exact residue pair | 9 | 10 | 2 | 0.222 | 0.200 |
| 3PWP | TCR*α* | Peptide position | 5 | 4 | 3 | 0.600 | 0.750 |
| 3PWP | TCR*β* | Exact residue pair | 9 | 17 | 3 | 0.333 | 0.176 |
| 3PWP | TCR*β* | Peptide position | 2 | 6 | 1 | 0.500 | 0.167 |

These results are consistent with the interpretation that the attention weights encode the correct peptide-recognition region from the sequence statistics alone, with a more reliable recovery at the level of the peptide position than at the level of the exact residue pair.

A sensitivity analysis has been carried out with respect to a recurrent-contact threshold, that is, contact_frequency ≥ 0.30, and the results are reported in Table 9. It is seen that the overlap metrics decrease as the threshold of the contact frequency increases, which is consistent with the expected reduction of |*S*_*C*_| to a smaller set of stable and persistent contacts. Under this stricter definition, a partial agreement of the exact residue pair is retained in case of TCR*β*, the precision being 0.222 along-with a recall of 0.200. The dependence of the overlap on the threshold indicates that the validation at the level of the exact residue pair is to be interpreted along-with the overlap at the level of the peptide position and the persistence score of the contacts, rather than in isolation.

**Table 9.** Sensitivity Analysis: Recurrent MD Contacts.

| **System** | **Chain** | **Overlap level** | **Precision** | **Recall** | **Interpretation** |
|---|---|---|---|---|---|
| 3PWP | TCRα | Exact pair | 0.111 | 0.167 | One recurrent CDR3α contact re-covered |
| 3PWP | TCRα | Peptide position | 0.200 | 0.500 | One of two recurrent peptide po-sitions recovered |
| 3PWP | TCRβ | Exact pair | 0.222 | 0.200 | Best recurrent exact-pair agree-ment |
| 3PWP | TCRβ | Peptide position | 0.500 | 0.250 | Attention localizes one recurrent β-chain peptide region |

## 5. Discussion

### 5.1. Attention as a Peptide-Region Hypothesis Generator

The evidence that is obtained from the crystallographic ground truth of 3PWP, the 50 ns trajectory, the maps of the contact frequency of the CDR3 region, along-with the analysis of the precision and the recall, supports a coherent and biologically grounded interpretation, namely that the attention weights of the proposed approach function as generators of a hypothesis regarding the region of the peptide rather than as predictors of the contacts at an atomic resolution. The clearest demonstration of this is the three-way concordance that is observed in case of 3PWP. The crystal structure identifies ASP99 along-with SER100 as the donors and the acceptors of the polar contacts that engage G4 and F5, the trajectory confirms D99-G4/F5 along-with S100-G4/F5/V6 as high-frequency contacts which are sustained over the simulation, and the model ranks D99-G4 (0.142) along-with S100-V6 (0.143) among the top-weighted pairs of the TCR*α*-peptide pathway. This convergence across three independent types of evidence, that is, crystallography, molecular simulation and the attention that is derived from the sequence, validates that the model has internalized the structural logic of the peptide recognition that is mediated by TCR*α* from the sequence statistics alone.

The peptide-position concordance observed for the TCR*α* pathway reinforces this interpretation. The model correctly identifies which part of the peptide surface is recognized, which is the primary information that is required for the downstream applications such as peptide substitution analysis, neoantigen prioritization and immunotherapy design, even where the precise geometry of the CDR3*α* residues at that interface is resolved only through structural simulation. For TCR*β*, the stronger exact-pair concordance, that is, a precision of 0.333, is consistent with the dominant specificity-determining role of CDR3*β* and with the correspondingly stronger sequence-level signal for the contact positions of the *β* chain in the training data.

### 5.2. Chain-Specific Asymmetry and the CDR3*β* Specificity Sign

In case of the 3PWP system, TCR*β* shows a better overlap of the exact residue pair with the simulation than TCR*α*. This asymmetry reflects the established biology of the interface. CDR3*β* is the primary specificity-determining loop, contributes the larger share of the binding energy of the peptide, and shows a greater positional conservation at the key contact residues across the pairs that share a specificity. The training corpus consequently contains stronger discriminative signals at the level of the sequence for the contact positions of the *β* chain, on account of which the MRMS weighting is more effective in identifying the correct individual residue pairs. Whereas, CDR3*α* contributes primarily through the localization of the position of the peptide, that is, by identifying which region of the peptide is recognized, rather than through the specification of the exact residue pair. This asymmetry has a direct practical significance. The predictions of the position of the peptide are actionable for an experimental follow-up in case of both the chains, whereas the residue-specific predictions of CDR3*α* carry a greater geometric uncertainty and are to be validated structurally before being used in the design of a mutagenesis experiment.

### 5.3. MD Contact Persistence Score as a Structural Confidence Metric

The CDR3 MD persistence score of 0.720 that is obtained for 3PWP provides a single-value MD-derived measure of the stability of the contact network, which complements the binding probability that is derived from the attention weights. The high value of this score for the PDB-resolved complex reflects the structural advantage of a crystallographically pre-organized interface, and indicates that the contacts which are highlighted by the attention weights are sustained over the trajectory rather than being transient in nature.

Combining the binding probability that is derived from the attention weights with the MD persistence score and the peptide-position overlap metrics offers a more complete picture of the quality of a predicted interface than any single descriptor alone. A high binding probability along-with a strong MD persistence and a high peptide-position overlap, as is observed in case of 3PWP, provides the highest confidence. This multimetric framework is proposed as a practical decision-support tool for hypothesis-driven TCR engineering and for the assessment of immunotherapy targets.

### 5.4. Non-CDR3 Contacts and Scope of the Attention Model

The analysis of the trajectory identified contacts outside the search space of the CDR3 region, that is, contacts of the framework region. These are excluded from the denominator of the precision and the recall, as the proposed approach operates exclusively on the CDR3 sequences and cannot by design encode a contact outside this region. Such contacts may represent stabilizing contributions to the interface which complement the recognition that is mediated by the CDR3 region. They are therefore to be reported as a structural context, along-with a motivation for a future extension of the model in which the full-length sequences of the chains are incorporated, rather than as the false negatives of the present attention model.

### 5.5. Why MRMS Helps

The MRMS criterion introduces a data-derived positional prior, which is computed once on the training partition and is held fixed thereafter. Two properties make it complementary to attention. First, attention is computed per input, and therefore cannot easily allocate capacity to those positions which are informative on average but not in any single sample. The MRMS criterion provides exactly such an average-information prior. Second, as the criterion is computed in a label-aware fashion, in which the relevance term uses the mutual information with the binding label, it directly aligns the positional capacity of the model with the discriminative task, in a way that the absolute or the rotary position embeddings, which are label-agnostic in nature, cannot. The interior maximum of the *σ*_w_-sweep at approximately 0.5 confirms that the pure relevance is sub-optimal, as those positions whose information is redundant with their neighbours should be down-weighted, and the significance term does so.

### 5.6. Epitope Bias in the Evaluation of TCR-Peptide Predictors

The epitope-identity control that is introduced in Section 4.3 indicates that a considerable part of the performance that is reported on the TPP-I and TPP-II tasks is attainable without using any information of the receptor. In case of TPP-II of the CROSSTCR data-set, NetTCR-2.0 and Cross-TCR Interpreter attain an AUC which is lower than that of the control, which indicates that the receptor is contributing nothing beyond the identity of the epitope in these two methods, and the two variants of ERGO-II exceed the control by 0.002 and 0.008 only. Whereas, in case of TPP-III, where the control is at chance for all the three data-sets, the proposed approach attains the highest AUC in all of them. These observations suggest that the values of AUC which are reported in the literature on the epitope-saturated partitions should be interpreted along-with such a control, as a high value may reflect the memorization of the epitope rather than the learning of the interaction. It is recommended that a control of this nature be reported in the future studies of TCR-peptide binding prediction.

### 2.7. Limitations

The following limitations of the present study are to be acknowledged. First, the proposed approach is outperformed by NetTCR-2.0 on TPP-I of the McPAS-TCR data-set, which, as discussed in Section 4.6, is the most epitope-saturated task under study, as its architecture does not permit the identity of the epitope to be utilized independently of the receptor; the same property is responsible for the improvement that is attained in the stringent tasks, and a design that combines the present interaction-based pathway with an explicit epitope representation is a natural next step. Second, the number of binding pairs available in TPP-I and TPP-III of the VDJdb and the McPAS-TCR data-sets varies from 5 to 21, on account of which the ranking of the models on these tasks is not significant and the conclusions regarding the stringent generalization rest primarily on TPP-III of the CROSSTCR data-set, which contains 659 binding pairs. Third, the models are fixed on the TPP-II task, and the values that are reported on it are optimistic to that extent, whereas TPP-I and TPP-III are not used at any stage of the selection. Further, the values that are reported for ERGO-II are to be read as a lower bound, as the data-sets of this study do not carry the gene segments and the MHC allele from which this method is reported to benefit. Finally, the structural validation rests on a single crystallographically resolved complex and on a single starting conformation, and a validation over a larger panel of resolved complexes would provide more robust contact statistics.

## 6. Conclusion

In this paper, a sequence-only deep learning framework is presented for the prediction of binding between a paired TCR*α*-TCR*β* receptor and a peptide. The proposed approach combines three ideas, namely a hybrid 26-dimensional residue encoding which fuses the one-hot identity of the residue with the Atchley descriptors, a tri-path cross-attention block which respects the heterodimeric and trimolecular geometry of the interface, and a mutual information based MRMS position-weighting scheme which aligns the capacity of the model with those residue positions that are most relevant to the binding. The approach has been applied to three data-sets, namely CROSSTCR, VDJdb and McPAS-TCR, under three tasks of increasing stringency, and has been compared with NetTCR-2.0, Cross-TCR Interpreter and ERGO-II, the last of which is evaluated with both of its encoders.

From the results it is seen that the proposed approach outperformed all the four existing models with respect to AUC-ROC and average precision in TPP-II and TPP-III of the CROSSTCR data-set, with non-overlapping confidence intervals, and that it attains the highest AUC in TPP-III of all the three data-sets. As the models of all the five architectures are fixed on TPP-II, the improvement that is attained on TPP-III is obtained on a task that is not used at any stage of the selection. An epitope-identity control is introduced, which indicates that the control is at chance only in TPP-III, and that in the remaining tasks a considerable part of the attainable performance does not require the receptor at all. The improvement that is attained by the proposed approach in the stringent tasks is therefore not a consequence of the memorization of the epitope. The differences between the areas under the curve were tested through DeLong’s test with the Holm correction, and the proposed approach attains a significantly higher area in eleven of the twenty comparisons, whereas it is not found to be significantly lower in any of them. An ablation confirmed that the MRMS criterion contributes consistently to the performance, and the *σ*_w_-sweep identified a value of approximately 0.5 as a robust operating point. A structure and molecular dynamics based validation further showed that the attention-derived residue pairs recover physically plausible contacts against the crystallographically resolved 3PWP complex and its molecular dynamics trajectory. The biological interpretability that is afforded by the three explicit cross-attention pathways, along-with the information-theoretic position weights and the structural validation, makes the proposed approach a candidate building block for the downstream immunotherapy and personalized vaccine pipelines, where the quality of the ranking and the attribution at the level of the residues matter as much as the overall accuracy.

## Code and Data Availability

An implementation of MIXaTCR, along-with the scripts that are used for the training and for the prediction, is available at https://github.com/sushmitapaul1/MIXaTCR under the MIT licence. The repository contains the residue encoding, the mutual information based MRMS criterion, the tri-path cross-attention architecture, the script that sweeps *σ*_w_ and trains the five-fold ensemble on a given training set, and the script that scores a list of receptor-epitope pairs and exports the three attention maps for the subsequent structural analysis. The training set along-with the three test sets of the CROSSTCR data-set, generated in the manner described in Section 3.1, are included in the repository as an example, so that the results that are reported on this data-set in Section 4 can be reproduced. The three source databases are available from the repositories that are cited in Section 3.1.1.

## Acknowledgements

SP was supported by the Interdisziplinäre Zentrum für Klinische Forschung (IZKF), Friedrich-Alexander-Universität Erlangen-Nürnberg (FAU, Projektnummer: P171). JV was supported by the Manfred-Roth-Stiftung, the Forschungsstiftung Medizin Uniklinikum Erlangen, the Hiege-Stiftung-Die Deutsche Hautkrebsstiftung, the German Ministry of Education and Research (BMBF) in projects e:Med MelAutim [01ZX2205A] and KI-VesD [16LW0338K], and the EU through the ERC Horizon 2020 grant CANCERNA [101057250].

